# Metagenome-assembled genomes of brown-alga-associated bacteria reveal high potential for polysaccharide degradation and indications of host-specificity in metabolic complementarities

**DOI:** 10.64898/2026.12.08.771882

**Authors:** Mark Stam, Jeanne Got, Pauline Hamon-Giraud, Corentin Lucas, Samuel Blanquart, Gabriel V. Markov, François Thomas, Ludovic Delage, Loraine Brillet-Guéguen, Benjamin Noel, Gurvan Michel, J. Mark Cock, Erwan Corre, Stéphanie Fouteau, Raphaël Méheust, Anne Siegel, Simon M. Dittami

**Author notes:** co-first authors (Mark Stam, Jeanne Got). co-last authors (Raphaël Méheust, Anne Siegel, Simon M. Dittami).

## Abstract

**Background:** Brown algae host taxonomically diverse, yet functionally conserved, bacterial communities. Metabolic complementarity between the algal and bacterial genome-scale metabolic networks has been proposed as a potential underlying mechanism of such associations. However, testing this idea on a large scale has been limited by the availability of paired host and symbiont genomic data.

**Results:** We assembled 1,085 metagenome-assembled genomes (MAGs) from 68 algal samples spanning 44 Phaeophyceae species and four related taxa using bacterial reads recovered as a by-product of the Phaeoexplorer sequencing project. The dataset was dominated by the phyla *Pseudomonadota* (60.4%, primarily *Alphaproteobacteria*), *Bacteroidota* (18.3%) and *Planctomycetota* (11.5%). Functional profiling revealed that *Bacteroidota* were enriched in ulvan-degrading families; *Planctomycetota* and *Verrucomicrobiota* were enriched in sulfatases acting on carrageenan- and FCSP-like polysaccharides; vitamin B12 biosynthetic capacity was mostly found in *Alphaproteobacteria*, particularly in the orders *Rhizobiales* and *Rhodobacterales*; and dehalogenase genes were enriched in *Pseudomonadota* and *Actinomycetota*, but near-ubiquitous across the dataset, consistent with adaptation to the algae’s halogenated metabolome. A large-scale complementarity screening exercise involving the pairing of metabolic networks constructed from the MAGs and 39 algal metabolic networks identified recurrent classes involved in the complementarity, such as carotenoids and to a certain extent acyl carrier proteins. Testing for host-specific complementarity, i.e. bacteria for which complementarity with their native hosts exceeded that with more distant algal relatives, yielded one statistically significant case after correction for multiple testing. With a relaxed threshold, the true rate was estimated to be around 4% among the tested bacteria. Despite showing the highest overall complementarity scores, Bacteroidia were significantly underrepresented among bacteria showing host-specific complementarity.

**Conclusions:** Predicted metabolic complementarity between brown algae and their associated bacteria is shaped primarily by the bacterium’s broader taxonomic group and general algal traits, rather than by host-specific complementarities. Nevertheless, genuine host-specific metabolic complementarity signals were detected thanks to the scale of the dataset examined. They provide a proof of concept for the role of complementarity in the assembly of algal microbiota. The MAG collection and the accompanying HoloInteract pipeline have been made publicly available to support future comparative and experimental work on alga-microbiota complementarity.

## Background

Brown algae (Phaeophyceae) are the dominant intertidal vegetation of temperate rocky coasts. They are important primary producers, shaping coastal ecosystems and structuring habitats. They therefore have a strong impact on fisheries, nutrient cycling, and carbon sequestration [1]. Due to their importance and their unique phylogenetic position within the Stramenopile lineage, brown algae are receiving increasing attention from large-scale sequencing projects, such as the Phaeoexplorer project [2], which has recently published 60 newly sequenced brown algal genomes.

Like other eukaryotes, brown algae live in close association with bacterial communities, which are found primarily on algal surfaces in biofilms [3], but sometimes also within algal tissues [4]. The composition of these bacterial communities is highly dynamic. It depends on the algal species, location, and season, and also varies between different parts of the thallus [5–7]. However, despite this variability, brown algae often harbor core microbial communities. Moreover, the microbial communities associated with algae, differ significantly from those in the surrounding water and sediments [8]. This is likely due to selective pressures exerted by the algae, possibly via properties of their surface metabolome [9]. These selective pressures are met by bacterial adaptations to the algal niche, such as the ability to metabolize halogenated compounds [10] and also to degrade the complex algal polysaccharides [11].

Previous studies have shown that brown algae are dependent on their microbiota for proper growth and development. A prominent example of such dependence is the bacterial production of morphogens, best studied in the green alga *Ulva* [12], but also described in the brown alga *Ectocarpus* [13]. Another example is the production of vitamins such as cobalamin by bacteria, which can be beneficial or essential for algal growth [14]. More generally, complementarity between microbial and algal metabolism, *i.e.* incomplete pathways in one organism that could be complemented by metabolic input from another symbiotic organism, has been proposed as an underlying factor for beneficial metabolite exchange [15]. Such metabolic complementarities can be predicted based on genome-scale metabolic networks, which are, in turn, based on the genomic information of the organisms [16]. Metabolic complementarity has been shown experimentally to predict some of the metabolites that become producible in algal-bacterial co-cultures [17], underlining the potential of genomic information to teach us more about host-microbiota interactions.

In this study, we have generated a dataset of 1,085 metagenome-assembled genomes (MAGs) of bacteria associated with different species of brown algae, which we assembled from non-target bacterial reads from the Phaeoexplorer project [2]. We then used this extensive dataset to explore general genomic features of these bacteria such as their ability to degrade algal polysaccharides, to cycle halogenated compounds, and to produce vitamin B12, but also to examine the specificity of metabolic complementarity between the bacterium and its algal host. Our working hypothesis is that, if metabolic complementarity is correlated with the occurrence of (mutually) beneficial metabolite exchanges between algae and their bacterial symbionts, we would expect bacteria and algae associated for long periods of time to develop increased complementarity. Our data highlight a small but statistically significant subset of bacteria for which this hypothesis is supported. We also show that, in these algal-bacterial pairs, metabolic complementarity does not develop equally frequently across different metabolic pathways, with fatty acid and carotenoid metabolism being particularly prone to generate or select for new and specific complementarities.

## Methods

### Genome processing

All analyses are based on the raw sequencing data generated as part of the Phaeoexplorer project [2]. A total of 68 algal samples were processed, of which 60 were sequenced only using Illumina technology, and 8 were also sequenced using Nanopore technology to improve assembly quality. Illumina reads were assembled using MEGAHIT (v1.2.9) [18] while MetaSPAdes (version 3.13.0) [19] was used when both Nanopore and Illumina reads were available. A detailed list of the used sequencing data is provided in Supplementary Table S1.

Assemblies were processed following the “Anvi’o User Tutorial for Metagenomic Workflow” (https://merenlab.org/2016/06/22/anvio-tutorial-v2/). Briefly, contig coverage values were calculated as the ratio of total length of mapped reads to the total length of the scaffold, using Bowtie 2 v2.4.2 for mapping [20]. Genes were predicted using Prodigal v2.6.3 [21] and contig taxonomic assignment was performed using Kaiju v1.7.4 [22]. The software EukRep was used to classify contigs as either algal or bacterial [23]. For each assembly, contigs longer than 1,000 bp were visualized in Anvi’o version 6.2 [24], and genomes were identified interactively on the basis of tetranucleotide frequency, read coverage, GC content and taxonomic profile. The resulting metagenome-assembled-genomes (MAG) were manually curated using RefineM v0.1.2 [25] to remove contigs with aberrant GC content, coverage, taxonomy and/or tetranucleotide frequencies. Assembly completeness and contamination of the different MAGs were assessed using CheckM2 v1.0.1 [26]. GTDB-Tk v2.4.0 was used to assign each MAG to a taxonomic group based on the GTDB classification (GTDB release220) [27,28]. MAGs with completeness >70% and contamination <10% were considered to be at least medium-quality draft genomes according to MIMAG standards [29]. Genomes were de-replicated using dRep (version v3.2.2) with an average nucleotide identity (ANI) threshold of 95% [30]. The most complete and least contaminated genome per dRep cluster was selected as the representative genome of the dRep cluster by maximising the score completeness - contamination.

### Marker gene-based analyses of community composition

The microbial composition within each metagenome was estimated using the Anvi’o scg-taxonomy workflow. This program searches for 22 single-copy core genes (SCGs, essentially ribosomal proteins) encoded within the assemblies and compares them to the GTDB database release 214 [28] using DIAMOND [31]. For each gene, it selects the best hit and stores the associated taxonomy in a table within the contig database. Reported values are raw coverages (not normalized as percentages) and reflect the abundance of the SCGs. The relative abundance of taxa across samples was calculated by dividing raw coverage by the total coverage of all taxa groups within the same sample. Only taxa accounting for more than 2% were reported.

### Phylogenomic Reconstruction of Bacterial MAGs

A maximum-likelihood phylogenomic tree was reconstructed using a concatenated alignment of 120 ubiquitous bacterial marker proteins. The alignment was generated using the GTDB-tk v2.1.1 (GTDB release 207) [27] based on the full dataset of 1,085 MAGs. Three MAGs (Acuticoccus__BSI__Ddic_M_CI2, Marinobacter_1__BSI__Esil1a_M_BG1, and Muricauda__BSI__Pflu_U_BE1) were excluded from the final alignment due to insufficient marker gene recovery, resulting in a final alignment of 1,082 genomes spanning 5,036 amino acid positions. Phylogenetic inference was performed using IQ-TREE (v1.6.12) [32]. The LG+F+I+G4 evolutionary model was identified as the best-fit model according to ModelFinder [33]. Branch support was assessed using 1,000 ultrafast bootstrap replicates [34]. The resulting tree was visualized and annotated using iTOL (v7.5.1) [35].

### Targeted analysis of pathways likely involved in host-microbe interactions

#### Analysis of community-wide B12 metabolism

All proteomes were subjected to annotation using KofamScan (version: 1.3.0) and the KOfam database (August 2022 release) [36]. Protein annotations were filtered first by e-value (≤1e-3) and the highest scoring hit per protein was taken. For each MAG, a list of KOfam accessions was provided as input to predict the KEGG modules using the program anvi-estimate-metabolism from the Anvi’o package (version 8). The B12 pathway was considered as complete [37] if the anaerobic or aerobic corrin ring biosynthesis modules (module accessions M00924 or M00925) and the nucleotide loop assembly module (module accession M00122) were over 80% complete (stepwise or pathwise completeness).

#### Analysis of Carbohydrate active enzymes (CAZymes)

Carbohydrate active enzymes and sulfatases were searched in each MAG using dbCAN2 [38] (the database V10 was used) and SulfAtlas [39]. This dataset was further analyzed with custom scripts in R. For each MAG, the number of genes predicted in each family was divided by the total number of predicted CDS in the MAG, to account for variable completeness. Differential abundance of enzyme families depending on bacterial phylum was analyzed using the Kruskal-Wallis test with Bonferroni correction of p-values, and considered significant when p.adj < 0.01. For selected families, a heatmap of the mean abundance was built using pheatmap, with row scaling using z-score normalization, euclidean distance and the complete clustering algorithm.

#### Analysis of the halogen metabolism (Halogenases and Dehalogenases)

Sequences of halogenase (HG) and dehalogenase (DHG) homologs were searched within the predicted proteomes of the 1,085 MAGs using BlastP queries with the Diamond tool [31] (version v2.1.13.167, default parameters), set to 30% amino acid identity and 50% sequence coverage. Eight HG families (Flavin-dependent halogenases (F-HGs), Non-heme iron-dependent halogenases (NI-HGs), SAM-dependent halogenases (S-HGs), Copper-dependent halogenases (Cu-HGs), Vanadium-dependent haloperoxidases (V-HPOs), heme iron-dependent haloperoxidases (HI-HPOs), metal ion-free haloperoxidases (MF-HPOs), and multicopper oxidases (MCOs)) and 12 DHG families (haloalkane dehalogenases (HLDs), haloacid dehalogenases (HADs), iodotyrosine dehalogenases (IYDs), fluoroacetate dehalogenases (FDHs), reductive dehalogenases (RDHs), glutathione S-transferase-like dehalogenases (GSTlDs), 4-chlorobenzoyl coenzyme A dehalogenases (4CBADs), 2,4,6-tribromophenol dehalogenase (TBPDs), diisopropyl-fluorophosphatase (DFPases), 2,6-dichloro-p-hydroquinone 1,2-dioxygenase (pcpAs), pentachlorophenol 4-monooxygenase (pcpBs), and halohydrin dehalogenases (HHDHs)), phylogenetically distinct, were selected along with several representative sequences to cover the entire range of each family (Supplementary Table S2; for reviews, see [40–42]); ultimately, only non-redundant hits were retained for analysis. This dataset was then used to quantify the absolute abundances of HG and DHG genes and gene families per MAG (Supplementary Table S3 and Supplementary Table S4). Abundances were normalized per 1,000 CDS for all organohalide-cycling genes, HG genes alone, and DHG genes alone. They were plotted as box plots in Excel separately for each bacterial phylum.

### Metabolic network analyses

An overview of the analyses performed on metabolic networks and metabolic complementarity is provided in Figure 1, and detailed methods are provided below

**Figure 1:**
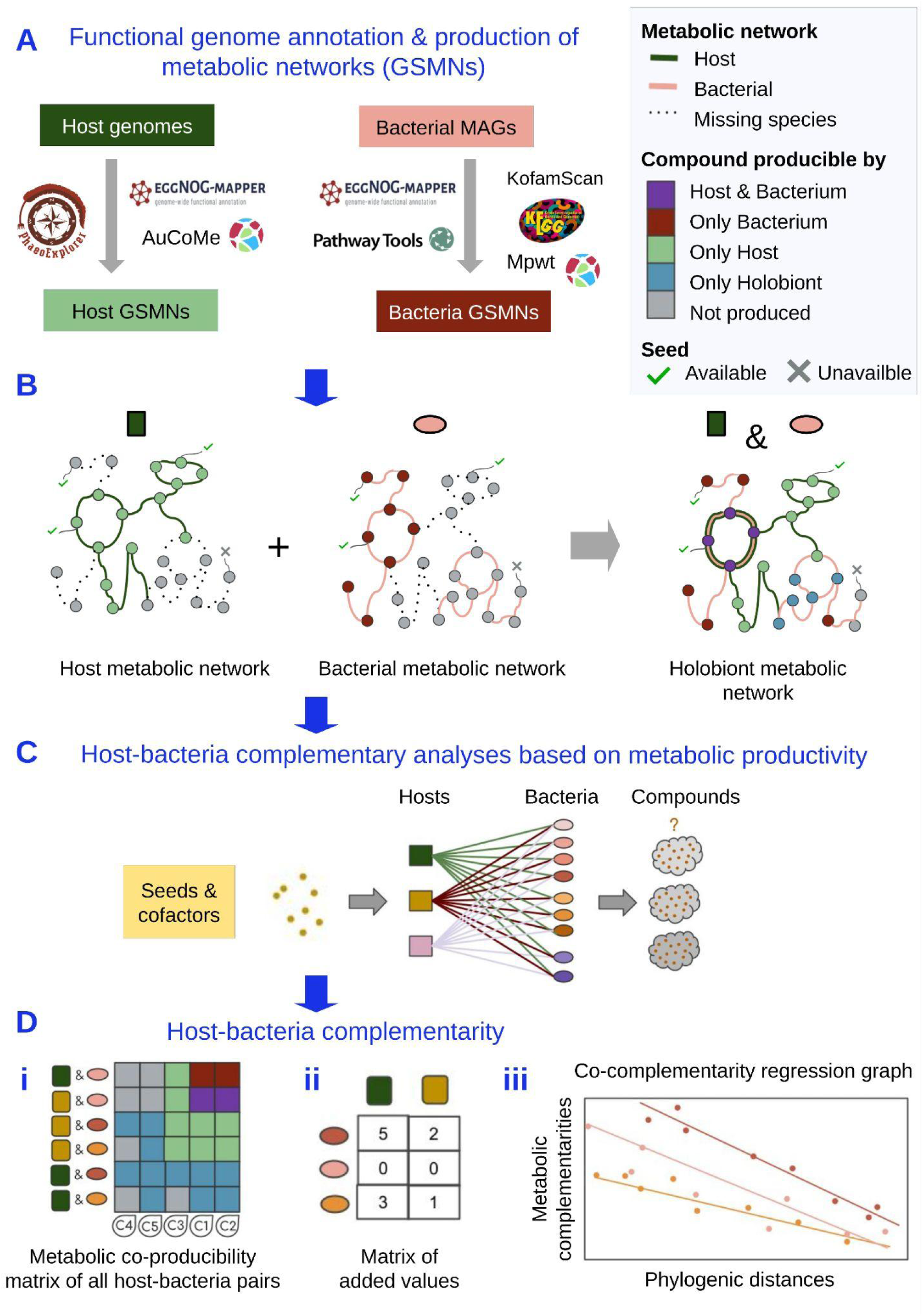
Workflow for the analysis of host–bacterium metabolic interactions. (A) Reconstruction of metabolic networks. One metabolic network was reconstructed per genome: algal networks with AuCoMe (Phaeoexplorer project), and bacterial networks from MAGs using EggNOG-mapper, KofamScan, Pathway Tools, mpwt and PADMet. (B) Metabolic modelling of an artificial holobiont. For each pair, three networks are compared: host, bacterium, and holobiont (the merger of both). Circles represent metabolites, and curves represent reactions catalysed by enzymes encoded in the corresponding genome. Seeds (grey cross and check mark) correspond to the growth medium. The scope (coloured circles) is the set of compounds predicted to be producible from the seeds by qualitative network analysis. Scope colours: purple, produced by both partners; burgundy, by the bacterium only; green, by the host only; blue, only in the holobiont, through presumed cross-feeding (added value); grey, not produced. (C) Screening of host–bacterium pairs. All host (squares)-bacterium (ovals) pairs were analysed with Holointeract metabolic_analysis (full option) to identify all potential added values. (D) Summary of results. Results are summarised as (i) a producibility matrix of all pairs, using the colour code in (B); (ii) a matrix of normalised added values per bacterium, with hosts ordered by phylogenetic distance; and (iii) a co-complementarity graph, where each line is a bacterium and each point a host–bacterium pair.

#### Genome-scale metabolic network reconstructions

Algal metabolic networks were reconstructed using AuCoMe v0.5.1, an automated tool designed to handle heterogeneous annotation issues and enrich networks with insufficient annotations using expertly annotated model species, as part of Phaeoexplorer project [2,43]. For bacterial metabolic network reconstruction, each of the 1,085 bacterial MAGs was first structurally and functionally annotated using EggNOG-mapper v2.1.9 [44] (with the options “-itype genome” and “-genepred prodigal”) and KofamScan [36] (version: 1.3.0). The KOfam database (August 2022 release) was used. Next, emapper2gbk v0.3.2 [45] was used on the EggNOG-mapper annotations to generate a GenBank file for each genome. KofamScan results were filtered by e-value (≤1e-3), and the best annotation for each protein was selected. A script was written to convert the results from KofamScan into flat input files for Pathway Tools. Then, mpwt v0.8.8 (https://github.com/AuReMe/mpwt) [45] was used to run the PathoLogic algorithm from Pathway Tools [46] separately for each annotation pipeline (EggNOG and KofamScan) and for each of the annotated MAGs using the MetaCyc v26.0 database [47–49]. The generated Pathway Genome Databases (PGDBs) were converted to the PADMet format using PADMet toolbox v5.0.3 (https://github.com/AuReMe/padmet/) [50] and the pgdb_to_padmet command with the following options: extract-gene, no-orphan. Then the padmet_to_padmet command was used to merge both PADMet files of the same MAG and the sbmlGenerator command was used to generate SBML files.

#### Metabolic complementarity between algal hosts and bacteria

Metabolic networks were then used to analyze the metabolic complementarity between the algal hosts and the bacteria (see [15]). However, we had to reduce the dataset for these analyses. Firstly, only one metabolic network was available per species in the Phaeoexplorer, resulting in 45 host species being considered. Four of these species were excluded from the original Phaeoexplorer publication due to the poor quality of their host genomes (*Asterocladon rhodochortonoides*, *Nemoderma tingitanum*, *Fibrocapsa japonica*, and *Ectocarpus* sp. 4), and were thus excluded from these analyses too. Finally, two additional hosts, *Ectocarpus* sp. 8 and *Ectocarpus* sp. 12, were excluded because their precise phylogenetic position had not been established (see section below). As a result, the metabolic complementarity analyses considered 39 algal metabolic networks (Supplementary Table S1) and the 730 bacterial MAGs derived from the corresponding sequencing runs (Supplementary Table S5). First, we examined each algal network and each bacterial network individually, and a discrete simulation was carried out to determine all metabolites within the network that could be reached using a given set of metabolites as input. The metabolites that entered the model were referred to as ’seeds’ in this paper, while those that were reachable are referred to as the ’scope’. The seeds correspond to 38 compounds found in natural seawater, i.e. 30 ions, 7 small molecules, and one vitamin. We furthermore included 24 metabolites as cofactors necessary to activate cycles in the network (5 nucleotides, one tRNA, 8 proteins, 2 acceptors, and 8 small molecules). These metabolites are listed in (Supplementary Table S6).

In a second step, each bacterial network was paired with each algal metabolic network (39x730=28,470 pairs), both networks were merged, and the scope of the merged network was examined using the Metage2Metabo v1.5.4 pipeline [45]. Metage2Metabo has been integrated into Holointeract’s “metabolic_analysis” command using the “full” option. Metabolites that were part of the scope of the merged network, but not of the individual networks, correspond to the potential “added value” of presumed cross-feeding interactions within a given artificial holobiont. A matrix describing the producibility of all compounds found in the scope of at least one holobiont is available in Supplementary Table S7. The HoloInteract package (https://github.com/AuReMe/HoloInteract) was developed specifically to address the biological questions of this study but is generalizable to any research aiming to compare the metabolic complementarity of multiple microbial communities associated with different hosts.

#### Metabolic co-complementarity between bacteria and their specific hosts

We next investigated whether the observed metabolic complementarities were specific to the algal samples from which they were derived. To do this, we assessed the "added value" of each bacterium-alga pair - that is, the number of metabolic compounds that became producible only in the pair, i.e. not by either partner alone. This value was normalized to account for differences in algal genome quality by dividing the added value of each pair by the average added value of all bacteria paired with that specific alga. A normalized added value greater than 1 indicates a higher-than-average complementarity, while a value less than 1 indicates the opposite, regardless of the overall quality of the algal network (Supplementary Table S8)

For each bacterium, we plotted the 39 normalized added values (one for each algal host) against the “host distance”-that is, the phylogenetic distance between (i) the alga from which the bacterium’s metagenome-assembled genome (MAG) was originally derived, and (ii) the alga used in the comparison. This “host distance” was extracted from the phylogenetic tree generated by Akita et al. [51] (Supplementary Table S9). These analyses were performed running the “coevolution” command of the Holointeract pipeline. We tested whether metabolic complementarity decreases with increasing host distance. To do so, we performed a Spearman correlation analysis between phylogenetic distance and the normalized added value for each bacterium using the scipy v1.11.4 package.

Lastly, p-values from the correlations were corrected for multiple testing using the Benjamini and Hochberg procedure [52]. Bacteria with negative slopes whose corrected p-values were ≤ 0.05 were considered significant and selected for downstream analyses. The taxonomic classes represented among the bacteria with significant slopes were compared to the classes represented in the entire data set using a binomial test, again with a Benjamini-Hochberg correction [52] to account for multiple testing.

#### Identification of metabolites driving the host-specificity of algal-bacterial cooperations

We conducted a targeted statistical analysis to determine which metabolites, produced through complementarities, were responsible for the decline in metabolic complementarity as host partners became evolutionarily more distant from the original host. First, we constructed a binary data matrix from the host-bacteria complementarity matrix. In this matrix, the rows represented every tested combination of bacteria and algae, and the columns represented all possible metabolites that any two partners could successfully produce (individually or with the holobiont). A score of 1 was assigned if a specific pair was predicted to synthesize a compound that neither partner could produce individually; otherwise, it was scored as 0.

Next, we sorted these pairings based on the host distance (see above), dividing the dataset into five distinct groups using quantile bins of the phylogenetic distance metric to ensure comparable sample sizes across groups, ranging from pairings with the original host to pairings with hosts that were phylogenetically distant from the original host. By summing the successful productions (the 1s) within each group, we tracked how the producibility of each metabolite changed with host distance.

We then applied a Chi-squared test to evaluate whether individual compounds deviated from a uniform distribution. After correcting for multiple statistical tests to avoid false positives using the Benjamini and Hochberg [52] procedure, we isolated a subset of significant compounds and verified that these molecules were significantly more frequently found in pairings with low host distance, suggesting they are drivers of host-specific metabolic adaptation. All these analyses are described in more detail in the document title “After_coevolution_steps_and_commands.pdf” which is available in our Zenodo deposit.

#### Enrichment analyses

To visualize the different groups of metabolites identified above, and to identify enriched classes of metabolites the Python package Ontosunburst v0.1.1 (https://github.com/AuReMe/Ontosunburst/) was used together with the MetaCyc ontology with the parameters “-a,” “--onto,” “—pcut” and the corresponding values “enrichment,” “metacyc,” and “deeper,” as well as the “-sl” parameter.

## Results

### Recovery of bacterial MAGs from algal samples

Leveraging the Phaeoexplorer project’s genomic resources (https://phaeoexplorer.sb-roscoff.fr/), we analyzed a comprehensive dataset encompassing all major orders within the Phaeophyceae. Preliminary analysis of these assemblies revealed the presence of bacterial contigs representing the algal-associated microbiota. For this study, we selected 68 samples comprising 44 brown algal species and four closely related taxa—to span the Phaeophyceae tree of life (Figure 2A). The selected species represent the broad ecological and morphological diversity of the group, including various intertidal and subtidal habitats, a range of multicellular complexities, and diverse biogeographic origins. All algae except those belonging to the Fucales and *Fibrocapsa japonica* were from long-term cultures and although many of them were treated with antibiotics [2] prior to sequencing, most still exhibit diverse associated bacterial communities (Supplementary Table S1).

**Figure 2.**
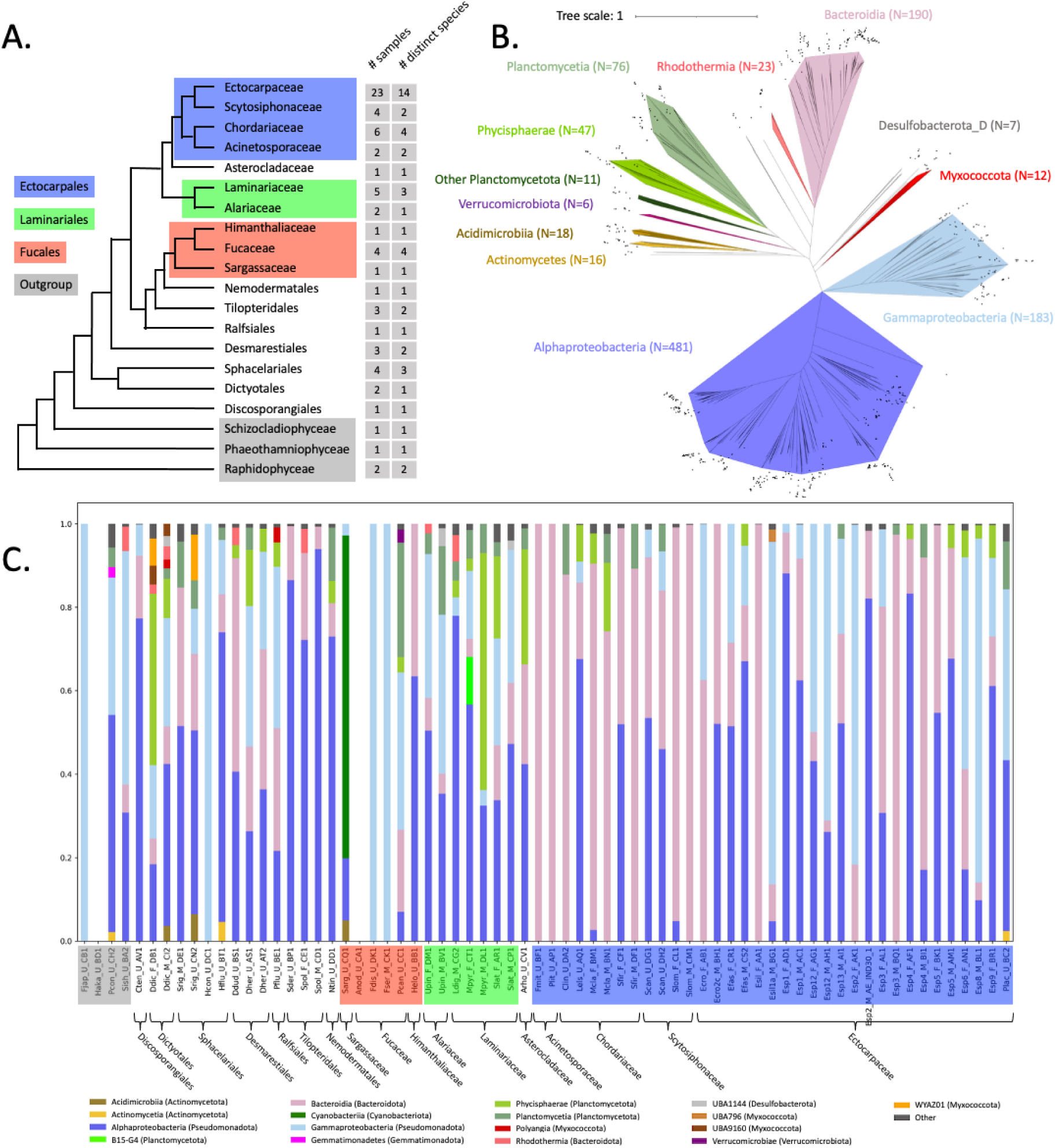
**A.** The diagram illustrates the diversity of brown algal hosts. **B.** Maximum likelihood phylogenetic tree inferred from the 1,085 MAGs. The maximum likelihood tree was constructed based on a concatenated alignment of 120 conserved bacterial marker proteins under an LG+F+I+G4 model of evolution and 1,000 ultrafast bootstrap replicates. Black filled circles indicate the representative MAGs. The complete phylogenetic tree is available in rectangular format in Supplementary Figure S3. **C.** Relative abundances of bacterial classes across 68 algal microbiota based on ribosomal protein rpS11. Bars represent cumulative relative abundance with color indicating taxonomic assignment at the class level. Colors on the x axis refer to legend of panel A. Raw data are available in Supplementary Table S5.

From the 68 algal samples, we reconstructed a total of 1,085 bacterial metagenome-assembled genomes (MAGs; Supplementary Table S5). Applying a stringency threshold of over 70% completeness and less than 10% contamination, 1,012 MAGs were classified as at least medium-quality. To minimize redundancy, we performed dereplication at 95% average nucleotide identity (ANI) within each sample, resulting in 631 genomic clusters, 589 of which contained at least one medium-quality representative. These 589 non-redundant genomes exhibited high assembly quality, with a median completeness of 99.26% and 527 genomes exceeding 90% completeness (Supplementary Table S5). The recovery of MAGs per sample was variable, ranging from zero in *Heterosigma akashiwo*, *Ascophyllum nodosum*, and *Sargassum natans* to a maximum of 73 in *Saccharina latissima* (Supplementary Table S1 and Supplementary Figure S1).

We assessed our genome recovery effectiveness by comparing the number of MAGs recovered to the number of unique ribosomal proteins S11 (rpS11) and L16 (rpL16) marker sequences within assemblies. The number of rpS11 and rpL16 proteins correlated with the number of MAGs reconstructed per sample (Supplementary Figure S1). The marker rpS11 was the most abundant ribosomal protein with a taxonomic classification in the 68 assemblies (n=1,222). A total of 982 rpS11 proteins were linked to a genome (meaning the protein is encoded on a contig binned into a MAG), while 117 MAGs did not encode an rpS11 protein. At the species level, rpS11 proteins represented 244 distinct species based on GTDB, for 201 of which a MAG was successfully reconstructed. Similar results were obtained using rpL16 (n=1,182), where 910 proteins were linked to a MAG, 185 MAGs do not encode any rpL16 protein, and 203 of the 294 identified species were represented by a reconstructed genome. Overall, the recovery success followed a predictable trend where lower marker abundance reduced the likelihood of reconstructing an associated MAG (Supplementary Figure S2).

### Diversity of microbial communities across brown algae

Taxonomic classification of the 589 non-redundant representative MAGs revealed a dataset dominated by *Pseudomonadota* (n = 356, 60.4%), followed by *Bacteroidota* (n = 108, 18.3%) and *Planctomycetota* (n = 68, 11.5%) (Figure 2B). Within the *Pseudomonadota*, diversity was heavily skewed toward *Alphaproteobacteria* (n = 270), which accounted for over 75% of the phylum’s representatives, while *Gammaproteobacteria* were represented by 86 MAGs. Other consistently recovered phyla were *Actinomycetota* (n = 28, 4.8%), *Myxococcota* (n = 9), and *Verrucomicrobiota* (n = 6). The remaining diversity consisted of low-occurrence lineages, including *Desulfobacterota_D* (n = 4), *Gemmatimonadota* (n = 4), and *Acidobacteriota* (n = 3).

Integration of the full set of 1,085 MAGs with their distribution across the 68 distinct algal samples highlights a stable microbiota associated with the Phaeophyceae. The *Bacteroidota* genus *Flagellimonas* emerged as the most prevalent taxon, with 59 MAGs recovered across 41 samples (60%). This was followed by members of *Pseudomonadota* that include the sphingomonad *Parasphingorhabdus* (35 samples) and *Henriciella* (26 samples), alongside ubiquitous marine lineages such as *Marinobacter* (24 samples) and *Alteromonas* (21 samples). Notably, the uncharacterized alphaproteobacterial genus GCA-2746425 was identified in 17 distinct samples, while other consistent members of *Pseudomonadota* included *Roseibium* (16 samples) and *Pseudosulfitobacter* (13 samples). Two prominent *Planctomycetota* genera were also present: *Botrimarina* (23 samples) and the uncharacterized genus JAHQVV01 (20 samples).

To assess the broader community structure beyond reconstructed genomes, we assigned rpS11-defined species groups to class-level lineages, using marker gene coverage as a proxy for relative abundance (Figure 2C). While two samples (*Heterosigma akashiwo* and *Ascophyllum nodosum*) yielded no rpS11 sequences, the remaining microbial communities were characterized by a prevalence of *Pseudomonadota*. Specifically, *Alphaproteobacteria* emerged as the most abundant class in 34 microbiota, while *Gammaproteobacteria* dominated 15. Although *Planctomycetota* and *Bacteroidota* were widely detected (in 58 and 35 samples, respectively), their relative dominance was more localized; *Bacteroidia* represented the most abundant class in 14 microbiota, whereas *Phycisphaerae* reached peak abundance in only two. Other lineages, including *Verrucomicrobiota*, *Actinomycetota*, *Desulfobacterota*, *Gemmatimonadota*, and *Myxococcota*, were detected sporadically with relative abundances ranging from 2% to 11%. Cyanobacteria accounted for 77% of the *Sargassum natans* microbial community (based on marker gene coverage), but overall read coverage for this sample was low, which explains why no MAGs could be reconstructed. Although likely influenced by laboratory culture conditions, this distribution underscores a structured bacterial community where a few dominant, ubiquitous classes coexist with a high diversity of rare bacterial taxa across the brown algal tree of life.

To understand the ecological roles of the brown algae-associated microbiota, we analyzed the MAGs for key metabolic capacities, specifically focusing on complex carbohydrate degradation, halogen metabolism and vitamins biosynthesis.

### The CAZyme repertoire largely differs across bacterial phyla

A total of 89,791 CAZymes and sulfatases (hereafter C/S) from 391 protein families were detected in the 1,085 MAGs. Among the most detected enzyme families were glycosyltransferases (GT2, GT4, GT51), glycoside hydrolases (GH3, GH23, GH33, GH103) and CBM50, potentially involved in bacterial polysaccharide synthesis and remodeling, including peptidoglycan and lipopolysaccharide. Other frequently detected C/S families involved in glycan degradation included GH13 (n=2888, including ɑ-amylase), GH16 (n=1746, e.g. laminarinase, carrageenase, agarase), AA3 (n=2155, mainly known in fungi for the stimulation of lignocellulose degradation), S1_15 (n=1283, N-acetyl-D-galactosamine-6-sulfate 6-O-sulfohydrolase), GH29 (n=1259, ɑ-fucosidase), S1_7 and S1_8 (n=1198 and 1136, respectively, kappa-carrageenan and ulvan sulfatases). The total number of predicted C/S genes in MAGs varied according to phyla (Figure 3A, Kruskal-Wallis ◻^2^ = 500, df = 12, P < 2*10^-16^). It was highest in the four bacterial phyla *Verrucomicrobiota* (39.9 ± 5.1 predicted C/S per 1000 CDS, mean ± s.e.m., n=6 MAGs) *Bacteroidota* (32.8 ± 0.9, n=213 MAGs), *Acidobacteriota* (31.0 ± 2.8, n=3 MAGs) and *Planctomycetota* (27.5 ± 0.8, n=134), far exceeding that of *Pseudomonadota* (14.5 ± 0.1, n=665; post-hoc Dunn’s test P_adj_ < 0.02). The same trend was found for the diversity of C/S, i.e. the total number of distinct C/S families represented in each MAG (Supplementary Figure S4). To better delineate the potential substrate niche of C/S-rich phyla, we looked for C/S families exclusively found or differentially abundant in one of the three phyla *Bacteroidota*, *Planctomycetota* and *Verrucomicrobiota*. Glycosyltransferases (GT) were excluded from this analysis as they are not typically involved in glycan degradation. A total of 74 C/S families were differentially abundant between the three phyla, while 70 C/S families were exclusively found in one of them (Supplementary Table S10). Among these, 67 families were richer in *Bacteroidota* (mostly GHs (n=38), CBMs (n=12) and PLs (n=11)), 44 families in *Planctomycetota* (mostly GHs (n=17) and sulfatases (n=12)) and 33 families in *Verrucomicrobiota* (mostly GHs (n=13) and sulfatases (n=11)). Focusing on selected C/S families with known activity towards glycans found in macroalgae and marine plants showed clear distinction between the three phyla (Figure 3B). MAGs from *Bacteroidota* were richer in C/S families targeting ulvan compared to *Planctomycetota* and *Verrucomicrobiota*, while the opposite was true for sulfatases targeting sulfated polysaccharides such as FCSP and carrageenan. Inter-phyla differences were also detected in the C/S families targeting similar substrates. For example, alginate was targeted more by PL6, PL7 and PL17 in *Bacteroidota*, PL14 and PL31 in *Planctomycetota* and PL15 in *Verrucomicrobiota* (Figure 3B).

**Figure 3.**
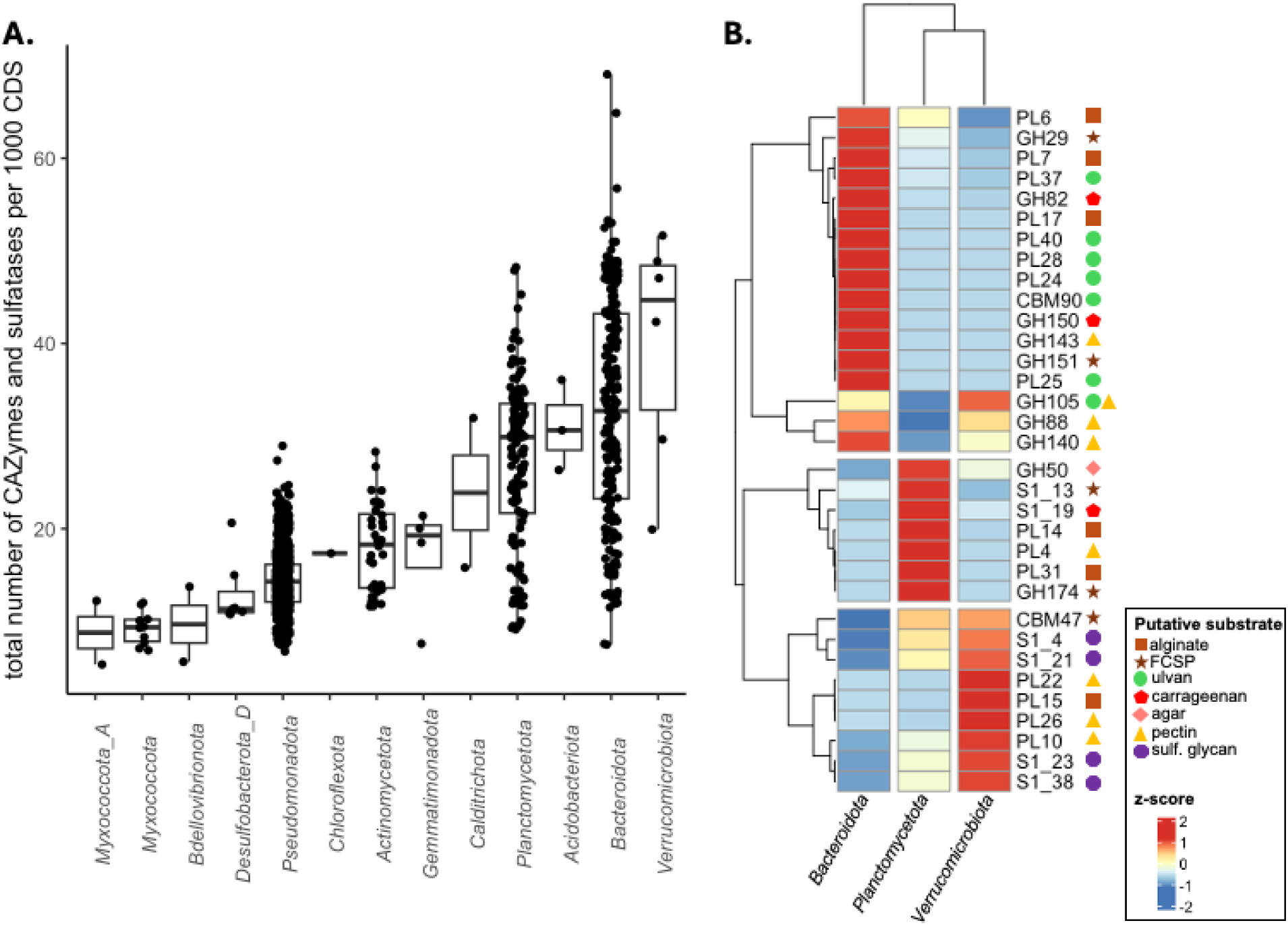
**A.** Total number of genes encoding CAZymes and sulfatases per 1000 CDS. **B.** Heatmap of the mean abundance of selected CAZyme and sulfatase families. The full dataset for all differential and exclusive families is available in Supplementary Table S10.

### Halogen metabolism

Brown algae produce a wide variety of organohalogen compounds [42], and several of the antibiotics used in Phaeoexplorer culturing are halogenated themselves, both of which are potential sources of selective pressure on the associated bacteria’s halogenation/dehalogenation capacity. We searched all 1,085 MAGs for genes from eight halogenase (HG) and twelve dehalogenase (DHG) families.

A total of 1,926 predicted halogenase (HG) and 5,685 dehalogenase genes were found, falling into 7 and 12 families, respectively (Figure 4A). Only 16 MAGs lack both HG and DHG genes, and those lacking a potential HG gene outnumber those lacking DHG genes (323 versus 91), suggesting that within bacteria associated with brown algae dehalogenation is more conserved than halogenation. The most common dehalogenases were haloacid dehalogenases (HADs n=1,158 genes) followed by haloalkane dehalogenases (HLDs n=1,094 genes), together accounting for ∼40% of all identified dehalogenases (Figure 4B). Another 30% were accounted for by three DHG families (4CBADs n=740, TBPDs n=481, and IYDs n=442). Among halogenases, flavin-dependent halogenases (F-HGs n=807; 42%) were the most abundant followed by haloperoxidases (50% comprising enzymes with a vanadate cofactor i.e. V-HPOs, with a heme iron cofactor i.e. HI-HPOs, or without any metal cofactor i.e. MF-HPOs; Figure 4C).

**Figure 4.**
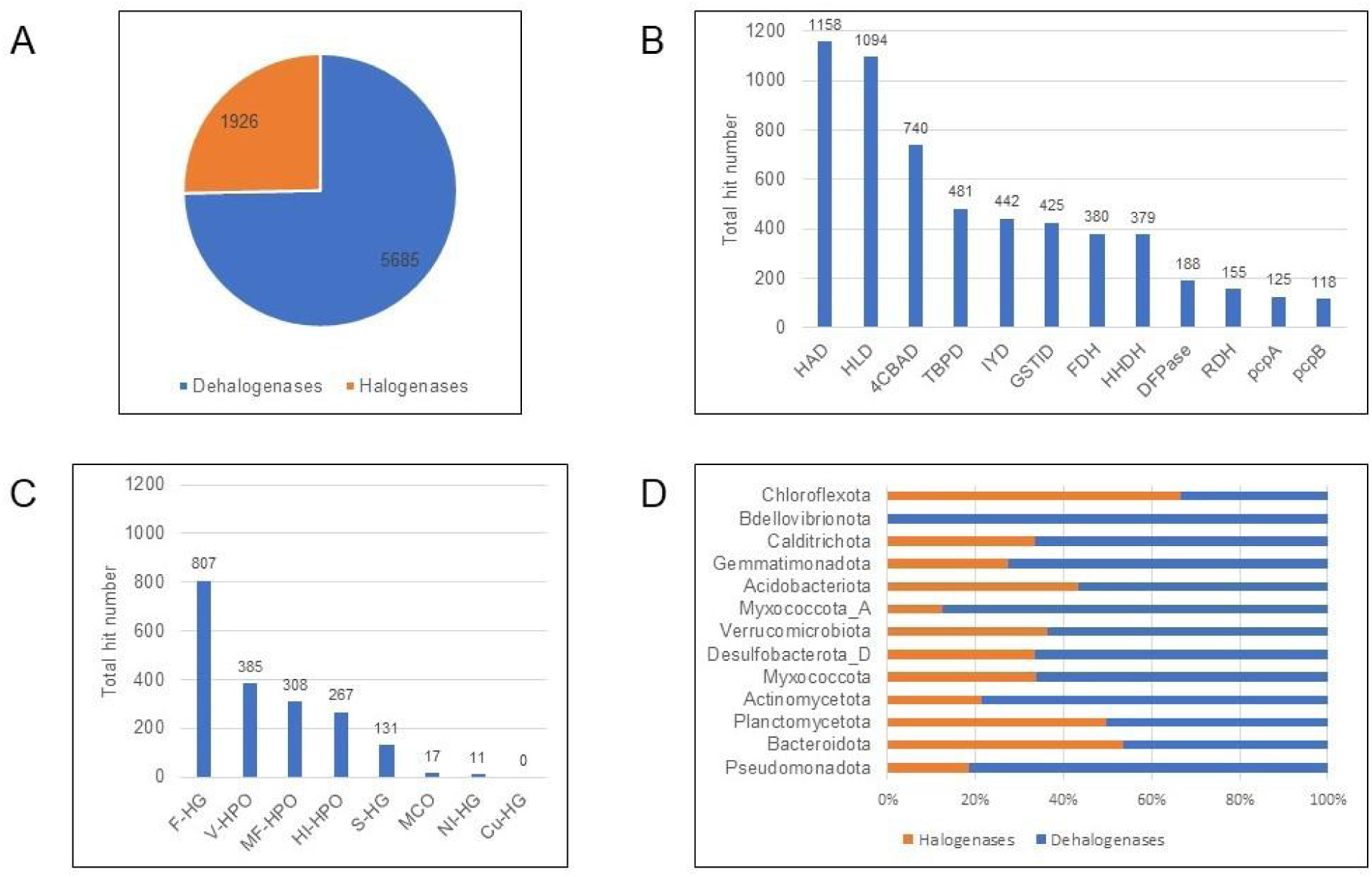
Overall distribution of organohalide-cycling genes. **A.** Distribution of Halogenases and Dehalogenases genes found in all MAGs. **B.** Distribution of Dehalogenase gene number by family. **C.** Distribution of Halogenase gene number by family. **D.** Representation of the proportion of halogenases vs. dehalogenases found per bacterial phylum with at least 10 reconstructed MAGs. Note that *Acidobacteriota*, *Bdellovibrionota*, *Calditrichota*, *Chloroflexota*, *Desulfobacterota_D*, *Gemmatimonadota*, *Myxococcota_A* and *Verrucomicrobiota* have fewer than 10 reconstructed MAGs in the dataset.

At the phylum level with at least 10 reconstructed MAGs (Figure 4D), DHGs dominated particularly in the *Pseudomonadota* and *Actinomycetota* (approximately 80%) while the *Bacteroidota* and *Planctomycetota* had similar numbers of HGs and DHGs. Normalizing to gene counts per 1,000 CDS (Supplementary Figure S5A-C) confirmed that *Pseudomonadota* and *Actinomycetota* had the highest density of DHGs (mean values = 1.68 and 1.20 genes/1,000 CDS respectively). In contrast, *Plantomycetota* (mean value = 0.62 genes/1,000 CDS) and *Bacteroidota* (mean value = 0.46 genes/1,000 CDS) are the richest in HGs. Analysis of these ratios at the gene family level (Supplementary Figure S5D-F) revealed similar patterns: the number of DHG families per 1,000 CDS is highest in *Pseudomonadota* (mean value = 1.12) and *Actinomycetota* (mean value = 0.74), whereas the number of HG families is higher in *Planctomycetota* (mean value = 0.52) and *Bacteroidota* (mean value = 0.34).

### *Alphaproteobacteria* are the main producers of vitamin B_12_

Genomic analyses revealed that 104 bacterial MAGs encode complete KEGG modules for *de novo* cobalamin biosynthesis, indicating a genetically encoded capacity for autonomous B_12_ production (Figure 5A). However, strict pathway completeness can be underestimated due to assembly gaps, non-homologous gene replacements, or functional enzyme overlaps. To account for these cases, we applied a more inclusive completeness threshold of 80%, which expanded the predicted B_12_-producing cohort to 266 MAGs. This biosynthetic capacity was overwhelmingly concentrated within the *Pseudomonadota* (253 of 266), specifically within the class *Alphaproteobacteria* (n=233). Within this class, members of the orders *Rhizobiales* (n=104) and *Rhodobacterales* (n=68) emerged as the primary producers (Figure 5B). Cobalamin biosynthesis capacity was not detected in *Bacteroidota*, *Planctomycetota* and *Verrucomicrobiota*. To validate these predictions, we employed the definition of a "core cobamide-producing set" as proposed by Shelton et al. [37], which consists of eight essential gene annotations shared across nearly all known B_12_ producers. These include three required for corrin ring biosynthesis *cbiL* (KOfam accession K03394), *cbiF* (K05936) and *cbiC* (K06042) in the anaerobic pathway which are orthologous to *cobI* (K03394), *cobM* (K05936) and *cobH* (K06042) respectively in the aerobic pathway. An additional five nucleotide loop assembly annotations *cbiP*/*cobQ* (6.3.5.10) (K02232), *cbiB*/*cobD*/*cobC* (6.3.1.10) (K02227/K02225), *cobU*/*cobP*/*cobY* (2.7.7.62) (K02231/K19712), *cobP*/*cobU* (2.7.1.156) (K02231) and *cobS*/*cob*V (2.7.8.26) (K02233) were considered. Using this signature, we identified 180 MAGs with high-confidence B_12_ pathways, most of which were nested within the 266 MAGs identified by our 80% threshold (Figure 5A). Together, these findings suggest that *Alphaproteobacteria*, particularly the *Rhizobiales* and *Rhodobacterales*, may function as the primary B_12_ providers within the brown algal microbiota, potentially supporting the growth of hosts that depend on an external B12 supply.

**Figure 5.**
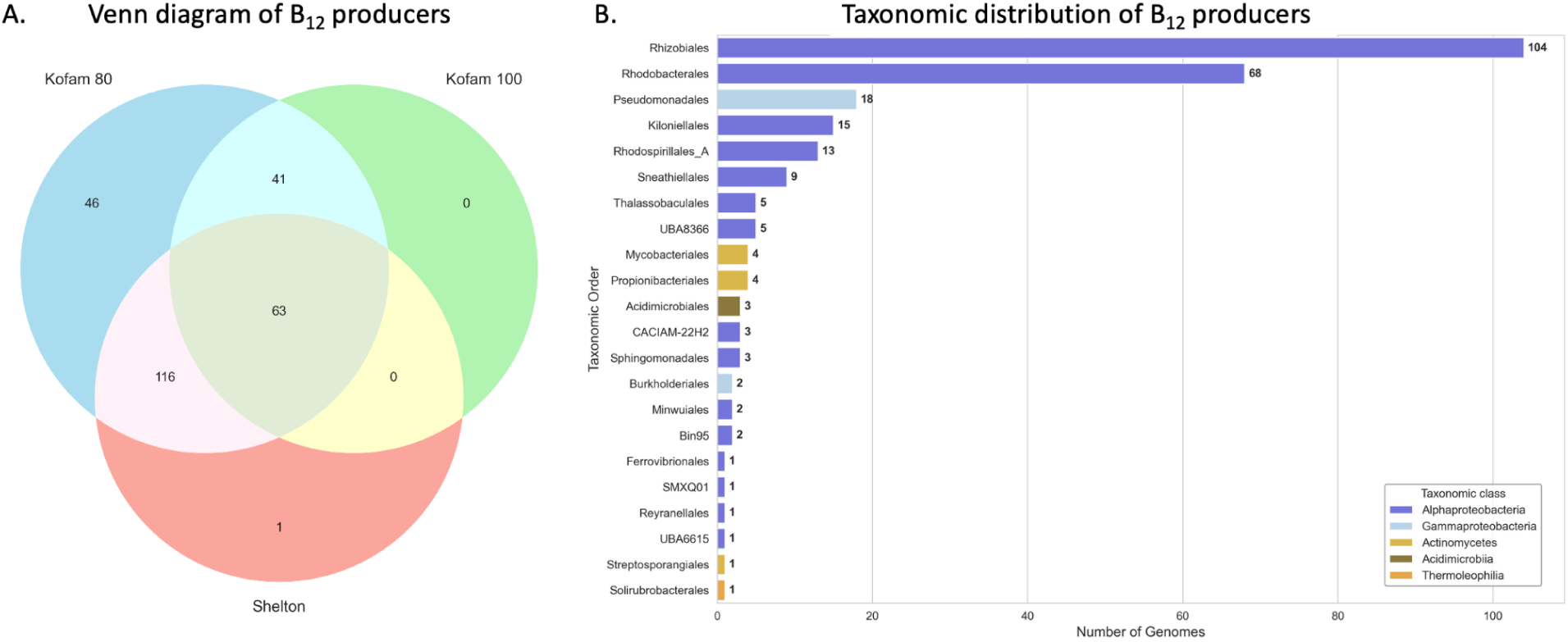
A. Shared and unique B12 producers across three protocols. The Venn diagram illustrates the overlap of genomes containing the vitamin B12 biosynthesis pathway as identified by three distinct criteria: Kofam modules with completeness greater than 80%, Kofam modules complete, and the Shelton definition. Circles are unweighted (fixed size) to clearly visualize the intersections between the search strategies. The intersection of all three sets represents the high-confidence core genomes for B12 synthesis, while unique segments highlight genomes identified exclusively by specific Kofam thresholds or the Shelton method. B. Taxonomic distribution of genomes encoding the B12 pathway using the 80% completeness threshold at the order level. The bar chart represents the genome count per taxonomic order, sorted by descending abundance. Colors denote the taxonomic class. The genomes encoding the B12 pathway is indicated in Supplementary Table S5.

### Patterns of metabolic complementarity across algal-bacterial associations

Metabolic complementarity was assessed for each of the 730 bacterial MAGs in combination with each of the 39 algal hosts (see Methods section for an explanation as on the reduction of the number of hosts considered for this analysis), resulting in a total of 28,470 comparisons. The results are available in Supplementary Table S7 and summarized in Figure 6. The heatmap in this figure illustrates different blocks of metabolites that become available in given host-microbe combinations, but are unproducible by the individual partners alone (i.e. neither of the partners alone has all of the enzymes necessary for generating the compound). Various shades of blue indicate how many of the examined bacteria are able to participate in the co-production of a given compound.

**Figure 6.**
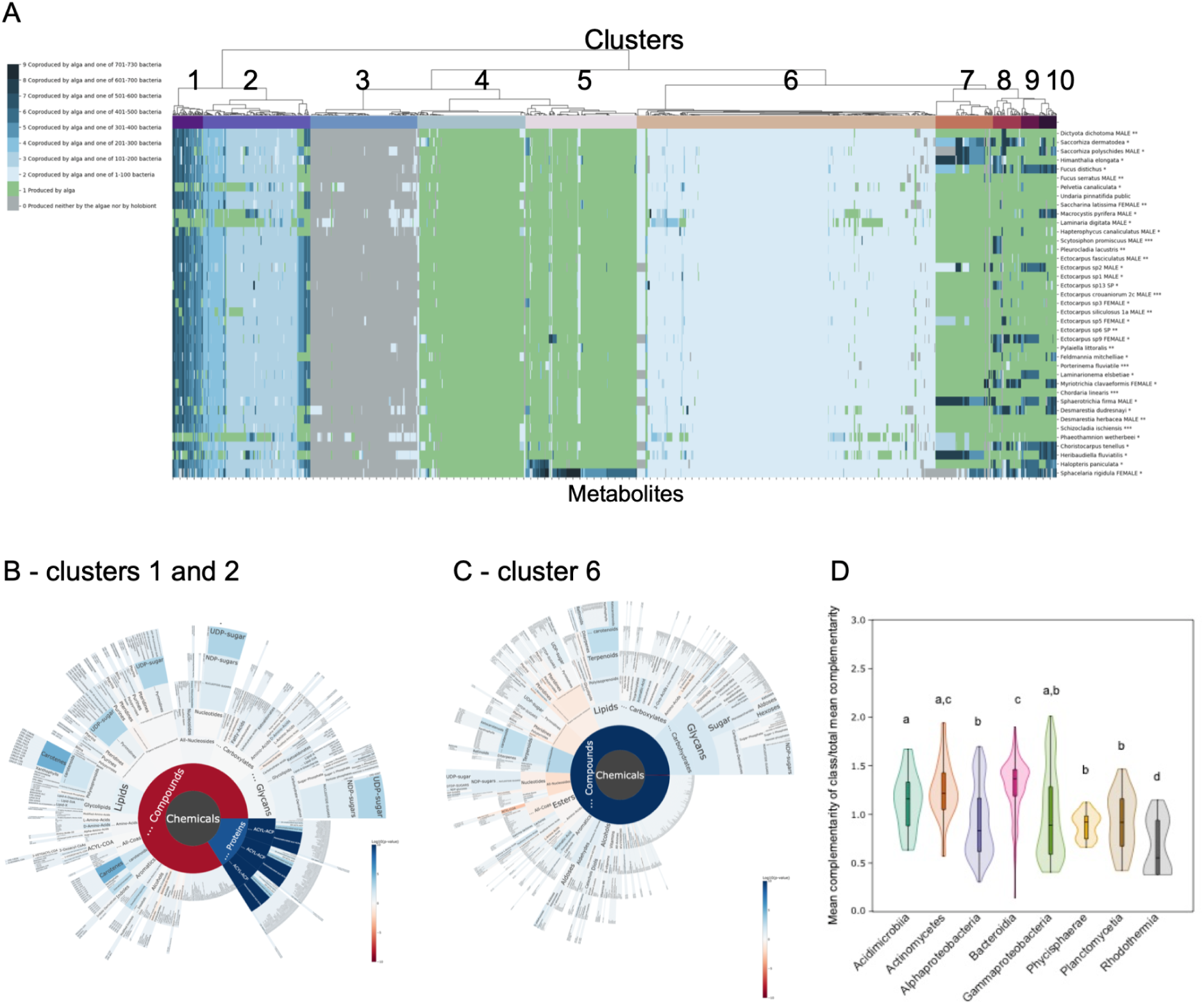
**A)** Heatmap showing metabolites producible by the pair but by neither partner alone. Each line corresponds to a holobiont and each column to a metabolite. The different shades of blue indicate the number of bacteria predicted to interact with the host to produce each compound from 1-100 bacteria for the lightest blue, to >700 for the darkest. Green indicates compounds produced by the alga, grey compounds are not produced. **B and C)** Sunburst plots showing the diversity of compounds predicted to be produced in different clusters. Please note that some compounds or classes of compounds have several parents and will therefore be displayed several times in the graph. Zoomable versions of panels A-C are available as Supplementary Figures S6-S8. **D)** Violin plots showing the mean relative complementarity for each bacterial class (only classes with at least 10 representatives are shown). Kruskal–Wallis test, p = 1.3*10^-20^; letters indicate significant differences between groups (p < 0.05) according to pairwise Mann–Whitney tests with Bonferroni correction.

Clusters 1 and 2 comprise metabolites that are predicted to be co-producible in numerous algal holobionts, most frequently in association with over 100 different bacterial taxa. Enrichment analyses (Figure 6B) show that within clusters 1 and 2, acyl carrier proteins (ACPs) are particularly overrepresented. ACPs are essential cofactors in the synthesis of fatty acids and polyketides and can be produced by both algae and bacteria.

Cluster 6, on the other hand, comprises mainly compounds that are predicted to be co-produced in cooperation with a relatively small number of bacteria (fewer than 100). This group is enriched primarily in secondary metabolites - most notably diterpenes and carotenoids - as well as in glycans (Figure 6C). Many of the carotenoids are predicted to be synthesized through a terminal biosynthetic step encoded by the bacterium (e.g., rhodopin) but their production would rely on an external supply of isoprenoid precursors which may be coming from the host.

Metabolic complementarity was highest in pairs comprising Bacteroidia, and to a lesser extent Actinomycetia, whereas Rhodothermia (15 MAGs) showed the lowest complementarity. Because incomplete or poorly annotated MAGs have more pathway gaps and can therefore show inflated complementarity, differences in genome completeness and annotation depth may contribute to these between-class differences. However, the ranking is consistent with the functional profile of these lineages (e.g. the high CAZyme content of Bacteroidota), which suggests that it reflects a genuine biological trend. (Figure 6D).

### A small subset of bacteria shows host-specific metabolic complementarity

After characterizing the global landscape of metabolic complementarity, we asked whether these patterns correspond to specific host–microbe associations. If complementary pathways that enhance joint metabolic capacity are favored by selection, we expect bacteria to show greater metabolic complementarity with their native hosts (in practice, the host from which the MAG was derived) than with more distantly related algal relatives. This would result in a negative correlation between metabolic complementarity and host evolutionary distance.

To test this hypothesis, we applied strict False Discovery Rate (FDR) corrections for multiple testing. Only one bacterium - an alphaproteobacterium from the *Tagaea* genus sequenced in the *Pleurocladia lacustris* sample (*Alphaproteobacteria__BSI__Plac_U_BC2*; Figure 7A) - showed a significant negative slope whereas no significant positive slopes were detected. Given the conservative and stringent nature of the test, this supports the existence of host-specific metabolic complementarity, albeit in a single case.

**Figure 7.**
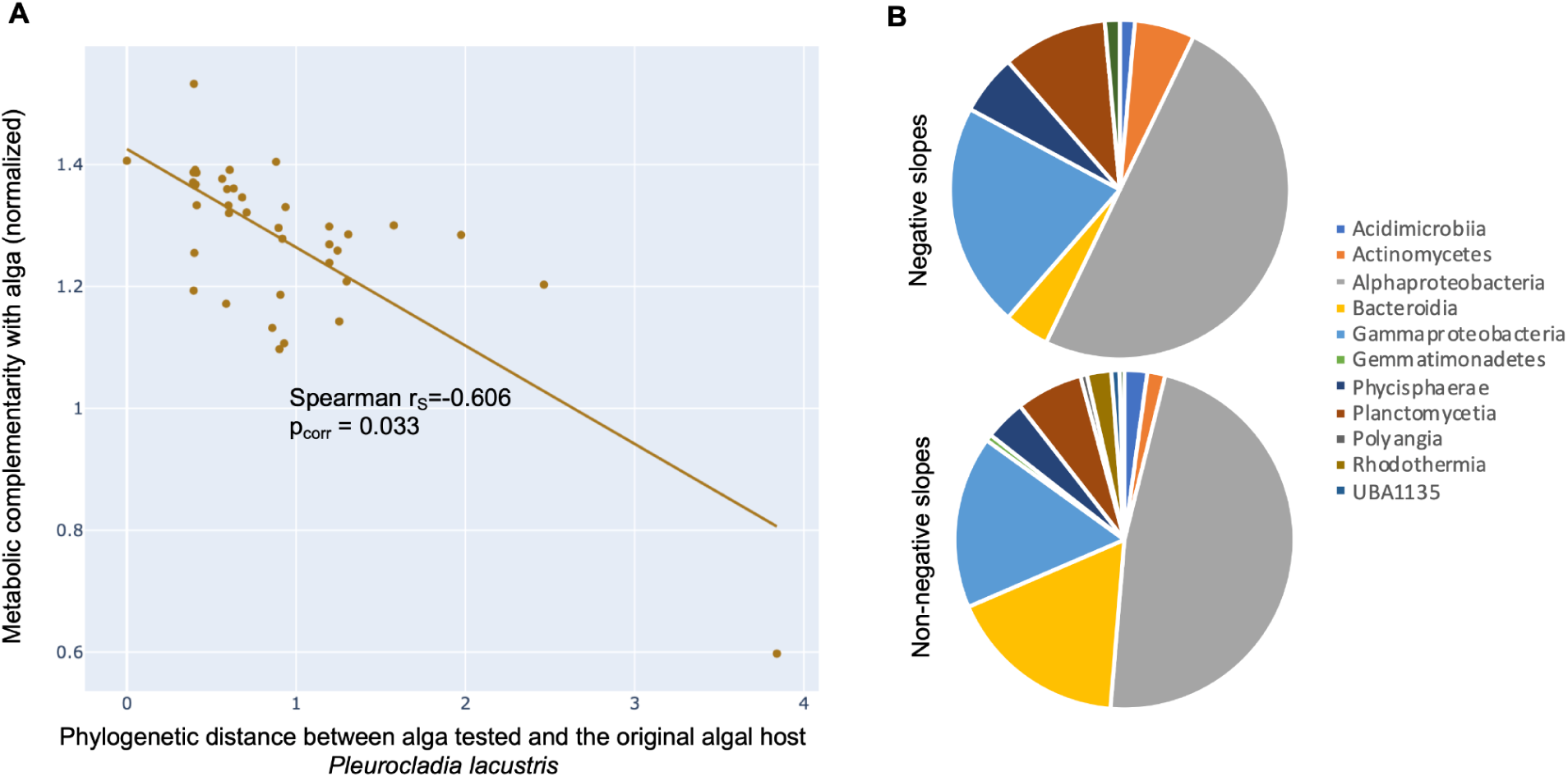
**A)** Example of the only bacterium, an *Alphaproteobacterium* from the *Tagaea* genus (*Alphaproteobacteria__BSI__Plac_U_BC2*), showing a statistically significant negative correlation between metabolic complementarity and the phylogenetic distance between its original algal host (*Pleurocladia lacustris*) and the test algae after correction for multiple testing. Each point represents the metabolic complementarity between this bacterium and one of the 39 algal hosts. The brown line indicates the fitted linear regression. **B)** Taxonomic composition at the class level for bacteria that exhibited significantly negative slopes if correction was not made for multiple testing (i.e. under relaxed conditions; upper pie chart) compared with all other bacteria (lower pie chart). While most taxa are similarly represented in both groups, *Bacteroidota* are significantly under-represented among bacteria with negative slopes p=0.019).

The conservative test likely obscures broader trends due to over-correction. To reveal these, we relaxed the statistical stringency by removing the multiple-testing correction, uncovering 47 MAGs with negative slopes. Although an estimated 39% of these are likely false discoveries (730 * 0.05 / 2 = 18.25 expected purely by chance) preventing reliable conclusions about individual taxa, the group as a whole remains valuable for examining collective patterns. We also found 26 bacteria with positive slopes under this relaxed test. Since positive slopes are biologically unlikely, the number detected (26), which is close to the expected false-positives count (∼18.25), is consistent with the statistical noise behaving as expected. From a taxonomic perspective (Figure 7B), the relaxed group showed distribution similar to all other bacteria, with one notable exception: *Bacteroidota* were significantly under-represented among the bacteria with negative slopes (binomial test, p_corr_=0.019), revealing patterns in how bacterial phyla complement host metabolic networks.

### Metabolites and potential interactions driving host-specificity

This analysis yielded 162 metabolites that significantly contributed to the negative slopes. Enrichment analyses (Figure 8) showed that among these metabolites, acyl carrier proteins (ACPs) and carotenoids (including the previously mentioned rhodopin) were particularly overrepresented. Overall, 47% of the metabolites in clusters 1 and 2 contributed to the negative slopes, compared with 11% in the entire dataset and 9% among metabolites in cluster 6, indicating that broad, widely co-producible compounds are disproportionately associated with the observed host-specific patterns.

**Figure 8:**
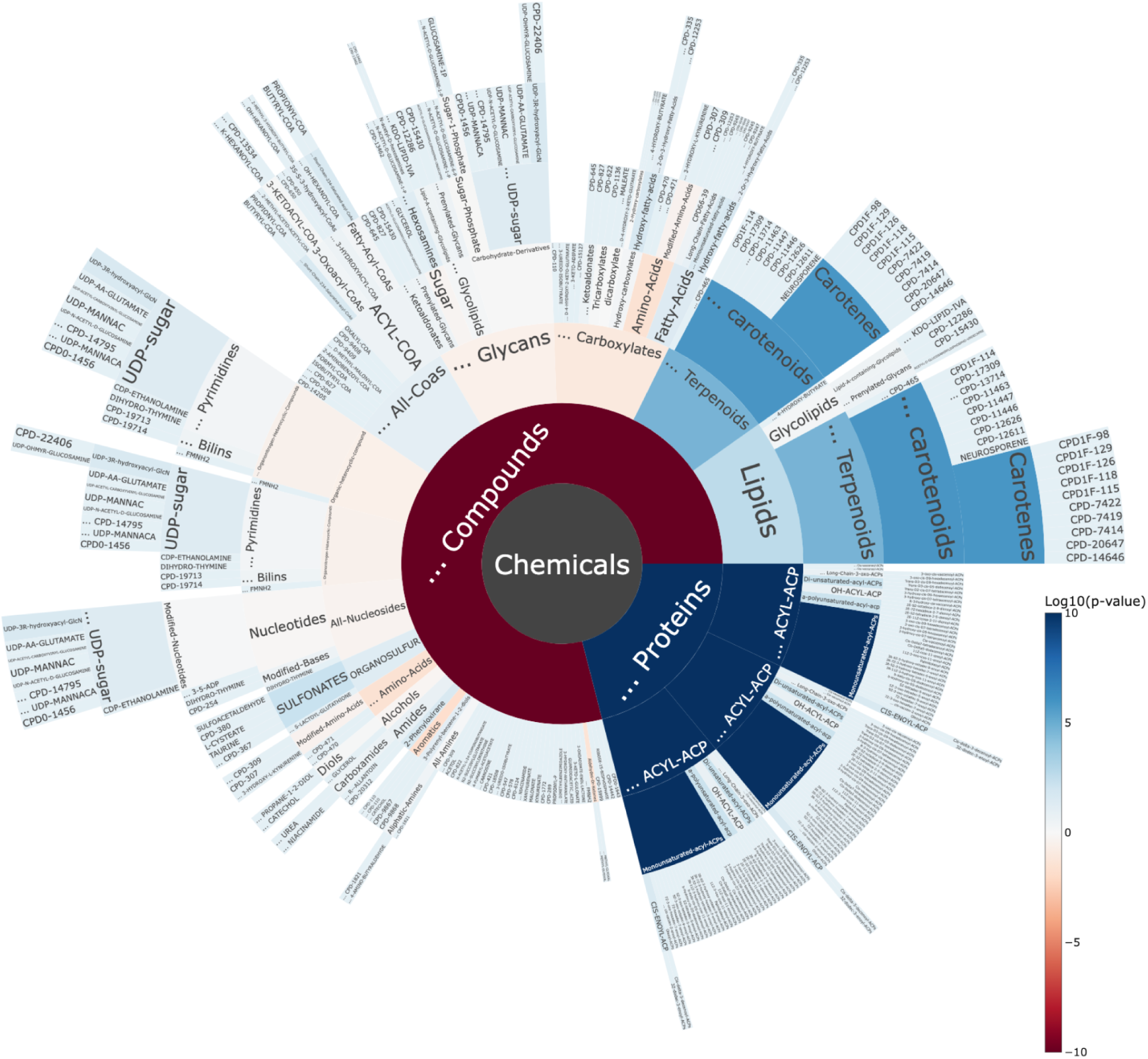
Sunburst plots showing the diversity of metabolites that significantly contribute to the negative slopes. These metabolites are enriched in compounds whose predicted co-producibility decreases with increasing algal phylogenetic distance. Note that some compounds or compound classes have multiple parent categories and therefore appear more than once in the plot. A zoomable version is available as Supplementary Figure S9.

### Identifying the benefiting partners in the interactions

Across all metabolites, our results indicate that in 26% of cases the host gained the ability to produce a new compound, in 39% of cases the bacterium benefited, and in 35% of cases both partners were likely to benefit (Supplementary Figure S10A). We also examined whether the distribution of bacterial versus algal benefits differed between metabolites associated with host-related patterns (i.e. those contributing to the negative slopes) and all other metabolites, and observed only minor differences: among the host-related co-produced metabolites, 23% benefited the host, 44% benefited the bacterium, and 33% benefited both. Lastly, we examined if there were clear patterns regarding which partner benefitted according to bacterial phylum, and found that the algal partner benefited most frequently in interactions with e.g. *Chloroflexota*, *Planctomycetota* and *Calditrichota*, and least frequently with *Bdellovibrionota. Bacteroidota* and *Pseudomonadota* were on an intermediate level (Supplementary Figure S10B).

## Discussion

### Genomic by-catch - a unique opportunity for large-scale analyses of microbiota

Brown algae represent a unique habitat for bacteria and attract specific and stable microbial communities; however, our understanding of the metabolic co-dependencies between these two compartments remains limited. In this study, we analyzed a comprehensive dataset comprising over 1,000 medium- to high-quality metagenome-assembled genomes (MAGs), recovered as a byproduct of a large-scale brown algal sequencing project [2]. We used these analyses to address fundamental questions regarding both the metabolic capacities of these bacteria and their symbiotic relationships with their hosts.

An important limitation of this dataset is its heterogeneous nature, due to the fact that samples were originally collected with the primary goal of sequencing host genomes. Consequently, host material was obtained from diverse sources, including field specimens (often whole tissues for Laminariales, or sperm cells for Fucales) and cultivated material. Some cultures were treated with antibiotics, though bacteria essential for algal survival by definition persist, while others were not. Several strains had also spent years under laboratory conditions. These variables most likely influence the composition of the microbiota observed at the time of harvesting, making direct comparisons of entire metagenomes across different samples challenging.

However, given the taxonomic breadth of the algae considered, such comparisons would be difficult even under ideal scenarios; variations in the natural habitats of the different species as well as differences in the time of harvesting are inevitable factors that, to a lesser extent, would also drive microbial divergence (e.g. [53]). Thus, the primary strength of this dataset, its extensive sampling across diverse algal lineages and geographic locations, inherently restricts sample-based comparisons and shapes the way we may question and analyze the dataset.

In light of these restrictions, we opted for a MAG-centered approach rather than treating each metagenome of the different algae as a whole. This approach involved evaluating the distinct genetic content, metabolic capacity, and potential host interactions of each individual genome. It also eliminates the complex effects that different completion levels of the MAGs would have on the metabolic complementarity analyses. To account for variations in quality across host genomes and their metabolic networks, which were present though far less pronounced than between MAGs, we introduced a normalization method based on the average metabolic complementarity of a host with all available bacteria.

The entire HoloInteract pipeline has been made freely available to the public via GitHub and can be adapted for numerous other use cases involving metabolic network and complementarity analyses. Overall, this manuscript thus extends metabolic network analysis to tens of thousands of in silico metabolic experiments. Alongside the in-depth analysis of genes likely involved in host-microbe interactions in 1,085 alga-associated MAGs, our study provides a number of new insights, which are discussed in the following paragraphs.

### Brown algal microbiota and their metabolic potential

Despite the biases in the sampling strategy, the taxonomic profile that emerges from our 1,085 MAGs; a strong dominance of *Pseudomonadota* (60.4%), chiefly *Alphaproteobacteria*, followed by *Bacteroidota* (18.3%), and *Planctomycetota* (11.5%), echoes previous reports on microbes of various other brown macroalgae, both based on 16S rRNA gene metabarcoding [e.g. 5,9,51] and shotgun metagenomic approaches [55,56]. This congruence across host taxa, oceans and sequencing approaches indicates the presence of a phylum-level "core" of brown-algal-associated bacteria, even though composition at finer taxonomic resolution remains host- and site-specific. One notable exception is *Planctomycetota*, which is comparatively underrepresented in some metabarcoding studies that use chloroplast-depleting primers, which also only poorly amplify *Planctomycetota* and *Verrucomicrobia* [57].

Beyond taxonomic composition, our functional analyses point to a difference in the metabolic capacities of the dominant bacterial phyla. The comparatively high CAZyme/sulfatase content of *Bacteroidota* relative to *Pseudomonadota*, for instance, is consistent with their presumed role as polymer-degradation specialists [58,59]. Interestingly, although *Planctomycetota* and *Verrucomicrobiota* also exhibit comparably high CAZyme densities, they clearly diverge from *Bacteroidota* in several ways. For one, *Bacteroidota* MAGs were enriched in ulvan-active families, whereas *Planctomycetota* and *Verrucomicrobiota* were biased towards sulfatases acting on FCSP- and carrageenan-like sulfated polysaccharides. These differences are likely to be indicative of different roles during the degradation of algal polysaccharides, enabling both phyla to thrive simultaneously but with different functional niches and possibly different localizations [60].

A related but largely independent axis of specialization emerged from organohalide-cycling genes. Dehalogenases were almost ubiquitous across the dataset, being present in all but 91 MAGs, which is consistent with brown algae’s status as prolific producers of halogenated metabolites [61], the halogenated antibiotics used in Phaeoexplorer culturing and the dehalogenase-dominated pattern recently reported across marine metagenomes more broadly [62]. However, this capacity was found in different lineages than polysaccharide degradation. Dehalogenase genes were most prevalent in the phyla *Pseudomonadota* and *Actinomycetota*, whereas the phyla *Planctomycetota* and *Bacteroidota* were comparatively enriched in halogenases.

The concentration of vitamin B12 (cobalamin) biosynthetic capacity in *Alphaproteobacteria*, and specifically in the orders *Rhizobiales* and *Rhodobacterales* (Figure 5), fits the established pattern that cobamide production is patchily but non-randomly distributed across bacterial lineages [37], and that many macroalgae, like many eukaryotic phytoplankton, are B12 auxotrophs dependent on bacterial provisioning. In the kelp *Nereocystis luetkeana*, near-complete B12 pathways were described in the highly abundant gammaproteobacterium *Granulosicoccus* [56], whereas in our dataset *Alphaproteobacteria* vastly outnumber *Gammaproteobacteria* as B12 producers (Figure 5B). This suggests that vitamin provisioning may be a convergent, taxonomically flexible function within brown algal holobionts filled by whichever lineage is locally abundant and metabolically equipped rather than a fixed association with a single bacterial group across all hosts.

Taken together, these patterns support the view that each of the dominant bacterial lineages recovered from brown algal metagenomes has evolved a distinct strategy for exploiting this habitat - from the broad-spectrum polysaccharide scavenging of *Bacteroidota*, through the more narrowly specialized, sulfatase-driven niche of *Planctomycetota* and *Verrucomicrobiota*, to the vitamin-provisioning role most commonly, but not exclusively, filled by *Alphaproteobacteria*. Rather than pointing to a single, uniform "brown algal microbiota function," our results are more consistent with a functionally structured community in which different taxa contribute complementary services to the holobiont - a picture that is increasingly emerging also from genome-resolved studies of other kelp and macroalgal systems [56,60].

### Metabolic complementarity as a driver of interaction

To identify metabolic pathways beyond the expected adaptations of bacteria to the algal niche, we examined the predicted metabolic complementarity between algal genome-scale metabolic networks and the bacterial MAGs that we recovered. The underlying hypothesis is that if the bacteria are able to fill gaps in the algal metabolic networks, this represents promising opportunities for beneficial interaction. We previously tested this concept with a small set of bacteria and one algal host, demonstrating that the predictions were at least partially fulfilled [17]. The extensive nature of our dataset in this study enables us to take a new perspective on metabolic complementarity. While we cannot verify each individual interaction, we can search for potential complementarities that are conserved across multiple algal and bacterial sequences, distinguishing them from rare complementarities. We commonly found complementarities regarding the production of acyl carrier proteins (ACPs), carotenoids and UDP-sugars.

ACP-related complementarities were the most enriched among the “common complementarities”. ACPs function as carriers of acyl intermediates during fatty acid biosynthesis [63], but unlike free CoA, these compounds were not included in the seeds (Supplementary Table S6). Because a single missing step in ACP-synthetic pathway can make a number of downstream ACPs unproducible, and in turn any complementing bacterial reaction would fill a gap potentially leading to the reachability of several ACPs, enrichment analyses are more likely to pick up on these complementarities. This is reinforced by our observation that the majority of predicted ACP complementarities follow an essentially identical presence/absence pattern across algal-bacterial pairs, which is more parsimoniously explained by a small number of recurring annotation gaps (Supplementary Table S7)

On the other hand, the carotenoid-related complementarities reflect the findings of a previous study of the carotenoid pathway in *Saccharina japonica* and *Cladosiphon okamuranus* [64]. This study showed that, although many early steps of carotenoid biosynthesis are broadly conserved in brown algae, several downstream steps remain poorly understood. These include the absence of a brown-algal equivalent of plant lycopene ε-cyclase, the conversion of β-carotene to zeaxanthin, the conversion of violaxanthin to neoxanthin, and the biosynthesis of fucoxanthin. This gap in knowledge may be partly due to the fact that the enzymes in brown algae involved in these steps have not yet been characterized, as has been suggested for the conversion of β-carotene to zeaxanthin, which may be catalyzed by a CYP97 P450 [64]. Bacteria may also play a role here. Indeed, bacteria living on the surface of brown algae are exposed to the same light conditions as their host. In microalgal blooms, associated bacteria have been shown to harbor carotenoid biosynthetic pathways for photoprotection [65]. Targeted experiments will be required to determine if the bacterial intermediates of such pathways really feed into algal carotenoid biosynthetic pathways to complete them, as our topological model would suggest. Lastly, the interpretation of UDP-sugar complementarities remains speculative: UDP-sugars are not intermediates of bacterial polysaccharide degradation - they may reflect reuse by the alga of monosaccharides released by bacterial degradation of algal polysaccharides [66–68] (a "recycler" role), but a genuine dependence on bacterial UDP-sugar synthesis cannot be excluded. The next logical step will be to test the merit of each of these hypotheses by targeted experiments.

### Specificity of metabolic complementarity

In many symbioses, vertically transmitted symbionts and their hosts evolve co-dependencies over evolutionary timescales. For example, the brown alga *Ectocarpus* sp. requires chemical signals such as kinetin from its associated bacterial biofilm to achieve normal development; under axenic conditions, it only exhibits a rudimentary, “ball"-like morphology [13,69]. In the same vein, bacteria also adapt to their hosts. Marine *Flavobacteriaceae* colonizing macroalgal phycospheres, for instance, exhibit host-driven evolutionary specialization, with genomes enriched in CAZymes tailored to degrade complex brown algal polymers like alginate and fucoidan [70]. These examples illustrate how algal surfaces act as specialized selective niches, actively shaping their microbial partners and vice versa.

Our working hypothesis was that, in stable host–microbe associations where such specific adaptations evolve, metabolic complementarity could emerge as a generic feature either evolving within long-term partnerships or being favored as a beneficial trait for colonizing different hosts. Our extensive dataset provided a unique opportunity to test this hypothesis. However, in this data set we anticipated finding not only vertically transmitted bacteria associated with the same algal host or species over evolutionary timescales, but also horizontally transmitted bacteria adapted to life on brown algae in general, and opportunistic bacteria randomly associated with the alga at the time of sampling [71]. Despite the noise introduced by these random associations, and after accounting for multiple testing errors by calculating the false discovery rate, we identified one alphaproteobacterium from the *Tagaea* genus (Alphaproteobacteria__BSI__Plac_U_BC2) sequenced with *Pleurocladia lacustris* that exhibited the highest metabolic complementarity with *P. lacustris*, with complementarity decreasing as hosts became more phylogenetically distant.

This observation is important: while it does not constitute proof of co-evolution of metabolic complementarity, it demonstrates that, in at least one of 730 cases, the complementarity between a bacterium and its native alga is host-specific, i.e. it exceeds that with more distant algal relatives beyond what is expected by chance. This serves as a proof of concept that metabolic complementarity is likely one of the factors contributing to the specific assembly of brown algae-associated microbiota. Based on less stringent testing without false positive rate correction, we estimate the true proportion of bacteria exhibiting host-specific complementarities may be higher, approximately 29 ( = 47 negative slopes - 18 expected false positives) out of 730, or ∼4%. The relatively low prevalence of such interactions may also explain why previous studies, particularly those based on smaller datasets (notably [72]), have not detected this signal.

Another interesting observation made in this paper was that bacteria showing signs of host-specific metabolic complementarity were more or less evenly distributed across bacterial phyla, as can be judged from the limited number of species. However, the *Bacteroidota* were significantly underrepresented among bacteria showing host-specific metabolic complementarity (negative slopes in the relaxed analysis; Figure 7B), despite exhibiting the highest overall complementarity with the examined algae in both our study (Figure 6D) and a previous study [72].

This taxonomic bias is consistent with the hypothesis that the *Bacteroidota* function primarily as highly flexible metabolic generalists [73]. Many of them may not adapt to a specific host. Furthermore, while *Bacteroidota* metabolism seems to be able to complement host metabolism at levels similar to those of other bacterial groups, as illustrated in Supplementary Figure S10B, metabolites that specifically characterize complementarities with *Bacteroidota*, rarely benefit the host: 6.2% of compounds vs. 25.3% for the entire dataset as shown in Supplementary Figure S10C. This suggests that, despite their high metabolic complementarity, *Bacteroidota* may generally be less beneficial to the host and may adopt a more commensal or even selfish lifestyle, potentially engaging in competitive, broad-scale polysaccharide degradation [58,59]. They may benefit from the algal host, but have little metabolic potential to provide specific metabolites in return. This contrasts with the *Rhodothermia* MAGs (n=15), which show relatively low metabolic complementarity with their algal hosts (Figure 6D), despite being phylogenetically close to the otherwise CAZyme-rich *Bacteroidota*. *Rhodothermia* (syn. *Rhodothermaeota*) are typically associated with thermophilic or halophilic environments rather than temperate macroalgal surfaces [74], so their presence here likely reflects transient or generalist marine occupants rather than algal-adapted symbionts — consistent with their poor metabolic integration with host metabolism. Given the small number of MAGs involved, this observation should be treated as preliminary.

In this context, the alphaproteobacterium from the *Tagaea* genus that exhibited the significant negative slope is of particular interest. Although its genome quality is high, it cannot be classified beyond the genus level, suggesting that no sequenced cultured isolate of the same species is currently available. It is one of the few bacteria with a complete vitamin B12 pathway, suggesting that it may have adopted a lifestyle that favors beneficial interactions with its specific host. There are indeed other examples of *Alphaproteobacteria* evolving specific interactions with their hosts. A prominent example is the mutualism between *Sulfitobacter* (strain SA11) and diatoms of the genus *Pseudo-nitzschia* [75]. In that system, the bacterium promotes host cell division by synthesizing the growth hormone indole-3-acetic acid (IAA) using diatom-secreted tryptophan, a tight chemical exchange where only specific strains of the diatom exhibit enhanced growth.

Another interesting analogy is the finding of an unknown alphaproteobacterium as the most abundant amplicon sequence variant (ASV) in a previous study of the *A. nodosum* microbiota [76]. In the present study no MAGs of this bacterium or any other bacteria were recovered from *A. nodosum* samples, but this is likely because the DNA extraction was carried out on algal sperm cells, which released from sexual structures, are motile, and are therefore less likely to associate with bacteria. Taken together, these findings are consistent with the view that some members of the *Alphaproteobacteria* are versatile symbionts capable of evolving highly tailored metabolic dependencies with specific eukaryotic hosts.

## Conclusions

We generated one of the largest genome-resolved surveys of brown algal microbiota to date by assembling 1,085 bacterial metagenome-assembled genomes from 68 Phaeoexplorer samples. We then used this survey to assess several genomic properties of different groups and to test whether metabolic complementarity between algal and bacterial metabolic networks is shaped by host specificity. Our results suggest that, in many cases, metabolic complementarity behaved less like a strict, co-evolved lock-and-key relationship and more like an opportunistic, competitive lottery. Whichever metabolically equipped bacterial lineage is locally available may tend to fill a given niche, largely independently of the particular algal host. However, broad taxonomic identity still constrains which niches a bacterium is likely to occupy. For example, *Bacteroidota* are generalist polysaccharide scavengers, while *Planctomycetota* and *Verrucomicrobiota* occupy a narrower, sulfatase-driven niche. *Alphaproteobacteria* are the likely main providers of vitamin B12. Nevertheless, phylogeny alone does not predict host integration. This is illustrated by the poor metabolic integration of the otherwise CAZyme-rich *Rhodothermia*.

Against this backdrop determined generally by symbiont taxonomy, we also detected a genuine, though rare, host-specific signal involving an alphaproteobacterium from the *Tagaea* genus and *Pleurocladia lacustris*. A relaxed analysis suggested a true prevalence of around 4% among the examined bacteria. However, this signal is weak and can easily be masked by noise from horizontally transmitted and opportunistic community members. Detecting it required a dataset that was an order of magnitude larger than those used in previous studies [72]. Nevertheless, its detection provides proof of concept that host-specific metabolic complementarity contributes to the specific assembly of brown-algal microbiota in some cases.

Two caveats apply. First, complementarity here is a computational prediction from genome-scale metabolic reconstructions rather than a directly measured metabolite exchange; the complementarities identified above will need targeted co-culture validation before they can be treated as biological exchanges. Second, the heterogeneous origin of the underlying samples, i.e., field- versus culture-collected material, variable antibiotic history, years of laboratory culturing for some strains, limits our ability to compare the symbiotic communities associated with different algae.

Beyond the hypotheses tested here, this study provides two lasting resources: the extensive MAG collection itself, spanning the taxonomic breadth of the Phaeophyceae, and the HoloInteract pipeline, both openly available and directly reusable for complementarity analyses in other host-microbiome systems. Looking ahead, it will be important to test whether the patterns identified here hold true at other scales, from intraspecific variation within a single algal species to comparisons across host phyla.

## Abbreviations

ACP: Acyl carrier protein
ANI: Average nucleotide identity
ASV: Amplicon Sequence Variant
C/S: CAZymes and sulfatases
CAZymes: Carbohydrate-active enzymes
CDS: Coding DNA sequence
DH: Dehalgenase
FDR: False discovery rate
GC: Guanine-Cytosine (content)
GTDB: Genome Taxonomy DataBase
HG: Halogenase
HPO: Haloperoxidase
MAG: Metagenome-assembled genome
MIMAG: Minimum information about metagenome-assembled genome
PGDB: Pathway Genome Database
SBML: Systems Biology Markup Language
SCG: Single-copy core gene

## Declarations

### Ethics approval and consent to participate

Not applicable. This study involves bioinformatic analysis of publicly available environmental metagenomic data and did not require ethical approval or participant consent.

### Consent for publication

Not applicable.

### Availability of data and materials

The raw sequencing reads (Phaeoexplorer) are available at the European Nucleotide Archive under accession PRJEB76691. The 1,085 MAGs, the metabolic networks (SBML), the lists of seeds and cofactors and the HoloInteract outputs are available via Zenodo at https://doi.org/10.5281/zenodo.23322335. The HoloInteract source code is available at https://github.com/AuReMe/HoloInteract. To facilitate further exploration and reuse of the metagenomes, the Phaeoexplorer portal (https://phaeoexplorer.sb-roscoff.fr) provides access to the raw data and supplementary file repositories, together with interactive visualization of selected class enrichment analyses (Supplementary Figures S6–S8). The individual algal species pages will also be extended to provide access to the MAGs associated with each host, along with a BLAST interface for sequence similarities searches against these MAGs.

### Competing interests

The authors declare that they have no competing interests.

### Funding

This work was funded by the ANR projects SEABIOZ (AAPG2020, ANR-20-CE43-0013) and HALOGEN (ANR-22-CE20-0025) and by the project ALGOMETABIONTE (MITI-CNRS).

### Authors’ contributions

MS and JG contributed equally as co-first authors, and RM, AS and SMD as co-last authors. MS, GM, RM, AS, and SD conceived and designed the study. JMC and BN coordinated the Phaeoexplorer sampling and sequencing. RM and SF performed the metagenome assembly, binning and MAG curation. RM performed the taxonomic classification, marker gene and phylogenomic analyses. FT carried out the CAZyme and sulfatase analyses. LD carried out the halogenase and dehalogenase analyses. RM carried out the vitamin B12 biosynthesis analyses. PHG reconstructed the algal metabolic networks. JG and CL reconstructed the bacterial metabolic networks. CL, PHG, and JG developed the HoloInteract pipeline. EC and LBG worked on the incorporation of the bacterial data into the Phaeoexplorer portal. JG and CL and SMD performed the metabolic complementarity and statistical analyses. MS, CL, SB, GVM, FT, LD, RM, AS and SMD interpreted the results. MS, JG, FT, RM, AS, and SMD wrote the original draft of the manuscript, and JG, SB, GVM, and JMC reviewed and edited it. All authors read and approved the final manuscript.

## Acknowledgements

We thank Jean-Charles Leclerc for statistical advice, Christian Jeanthon for pointing out helpful literature, and Cathy Pfister and Catherine Leblanc for helpful discussions. We thank the GenOuest bioinformatics core facility (https://www.genouest.org) for providing the computing infrastructure. We are grateful to the Roscoff Bioinformatics platform ABiMS (http://abims.sb-roscoff.fr), part of the Institut Français de Bioinformatique (ANR-11-INBS-0013) and BioGenouest network, for providing computing and storage resources.

## Supplementary figures and Tables

**Supplementary Figure S1:** Number of MAGs reconstructed, number of ribosomal proteins S11 and L16 detected across the 68 algal samples.

**Supplementary Figure S2:** Comparative distribution of SCG marker coverage across binning states. Violin plots represent the log10-transformed coverage of single-copy genes (SCGs) for ribosomal proteins rpL16 and rpS11. The distributions are split by binning status (i.e the marker is encoded on a contig binned into a MAG). Horizontal dashed lines indicate the median and interquartile ranges.

**Supplementary Figure S3:** Maximum likelihood phylogenetic tree inferred from the 1,085 MAGs. The maximum likelihood tree was constructed based on a concatenated alignment of 120 conserved bacterial marker proteins under an LG+F+I+G4 model of evolution and 1,000 ultrafast bootstrap replicates.

**Supplementary Figure S4:** Total number of CAZyme and sulfatase families per 1000 CDS.

**Supplementary Figure S5:** Ratio analyses of total organohalide-cycling genes and gene families normalized per 1000 CDS. A. and D. for Halogenases+Dehalogenases (HG+DHG) altogether. B. and E. for Dehalogenases (DHG) alone. C. and F. for Halogenases (HG) alone.

**Supplementary Figure S6:** Heatmap showing metabolites producible by the pair but by neither partner alone. Each line corresponds to a holobiont and each column to a metabolite. The different shades of blue indicate the number of bacteria predicted to interact with the host to produce each compound from 1-100 bacteria for the lightest blue, to >700 for the darkest. Green indicates compounds produced by the alga, grey compounds not produced.

**Supplementary Figure S7:** Sunburst plots showing the diversity of compounds predicted to be produced in clusters 1 and 2. Please note that some compounds or classes of compounds have several parents and will therefore be displayed several times in the graph (html file ontosunburst_heatmap_algae_clusters_1_and_2_versus_1512_compounds.html is available in https://zenodo.org/records/23322335/files/ontosunbursts.zip?download=1).

**Supplementary Figure S8:** Sunburst plots showing the diversity of compounds predicted to be produced in cluster 6. Please note that some compounds or classes of compounds have several parents and will therefore be displayed several times in the graph (html file ontosunburst_heatmap_algae_cluster_6_versus_1512_compounds.html is available in https://zenodo.org/records/23322335/files/ontosunbursts.zip?download=1).

**Supplementary Figure S9:** Sunburst plots showing the diversity of metabolites that significantly contribute to the negative slopes identified in Figure 7. These metabolites are enriched in compounds whose predicted co-producibility decreases with increasing algal phylogenetic distance. Note that some compounds or compound classes have multiple parent categories and therefore appear more than once in the plot (html file ontosunburst_162_versus_1512_cpds.html is available in https://zenodo.org/records/23322335/files/ontosunbursts.zip?download=1).

**Supplementary Figure S10:** Distribution of metabolic beneficiaries among metabolites associated with host-related patterns in metabolic complementarity. Metabolites were classified as “host-benefiting”, “bacteria-benefiting”, or “benefiting both” (the latter only in Panels A and C) depending on which partner(s) possessed the metabolic reactions required to produce the compound in isolation. A) Bar plot comparing metabolites contributing to host-related patterns (“host-specific”) with all other metabolites (“non-specific”). B) comparison of the proportion of host-benefitting vs bacterium-benefitting metabolites across bacterial phyla. C) comparison of the proportion of host-benefiting metabolites specifically for Bacteroidota; Bacteroidota-biased compounds were defined as compounds that appear twice as frequently in the added values of Bacteroidota compared to other bacteria. Such compounds only rarely benefit the host.

## Notes

https://github.com/AuReMe/HoloInteract

https://doi.org/10.5281/zenodo.23322335

https://phaeoexplorer.sb-roscoff.fr

### Competing Interest Statement

The authors have declared no competing interest.

