## Supplementary Figure for "Metagenome-assembled genomes of brown-alga-associated bacteria reveal high potential for polysaccharide degradation and indications of host-specificity in metabolic complementarities"

**Supplementary Figure S10:** Distribution of metabolic beneficiaries among metabolites associated with host-related patterns in metabolic complementarity. Metabolites were classified as “host-benefiting”, “bacteria-benefiting”, or “benefiting both” (the latter only in Panels A and C) depending on which partner(s) possessed the metabolic reactions required to produce the compound in isolation. A) Bar plot comparing metabolites contributing to host-related patterns (“host-specific”) with all other metabolites (“non-specific”). B) comparison of the proportion of host-benefitting vs bacterium-benefitting metabolites across bacterial phyla. C) comparison of the proportion of host-benefiting metabolites specifically for Bacteroidota; Bacteroidota-biased compounds were defined as compounds that appear twice as frequently in the added values of Bacteroidota compared to other bacteria. Such compounds only rarely benefit the host.

### Supplementary Figure 1

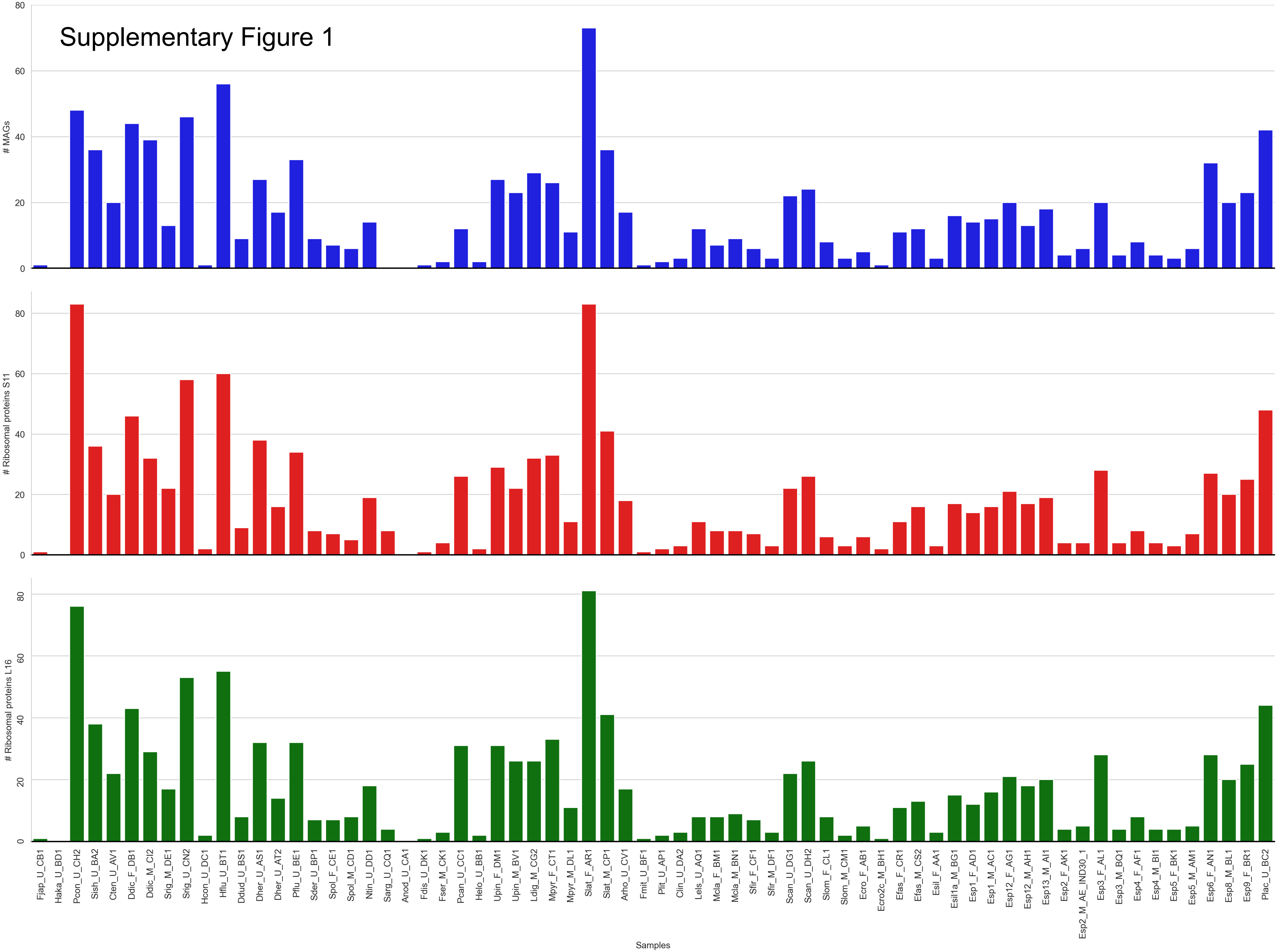

### Supplementary Figure 2

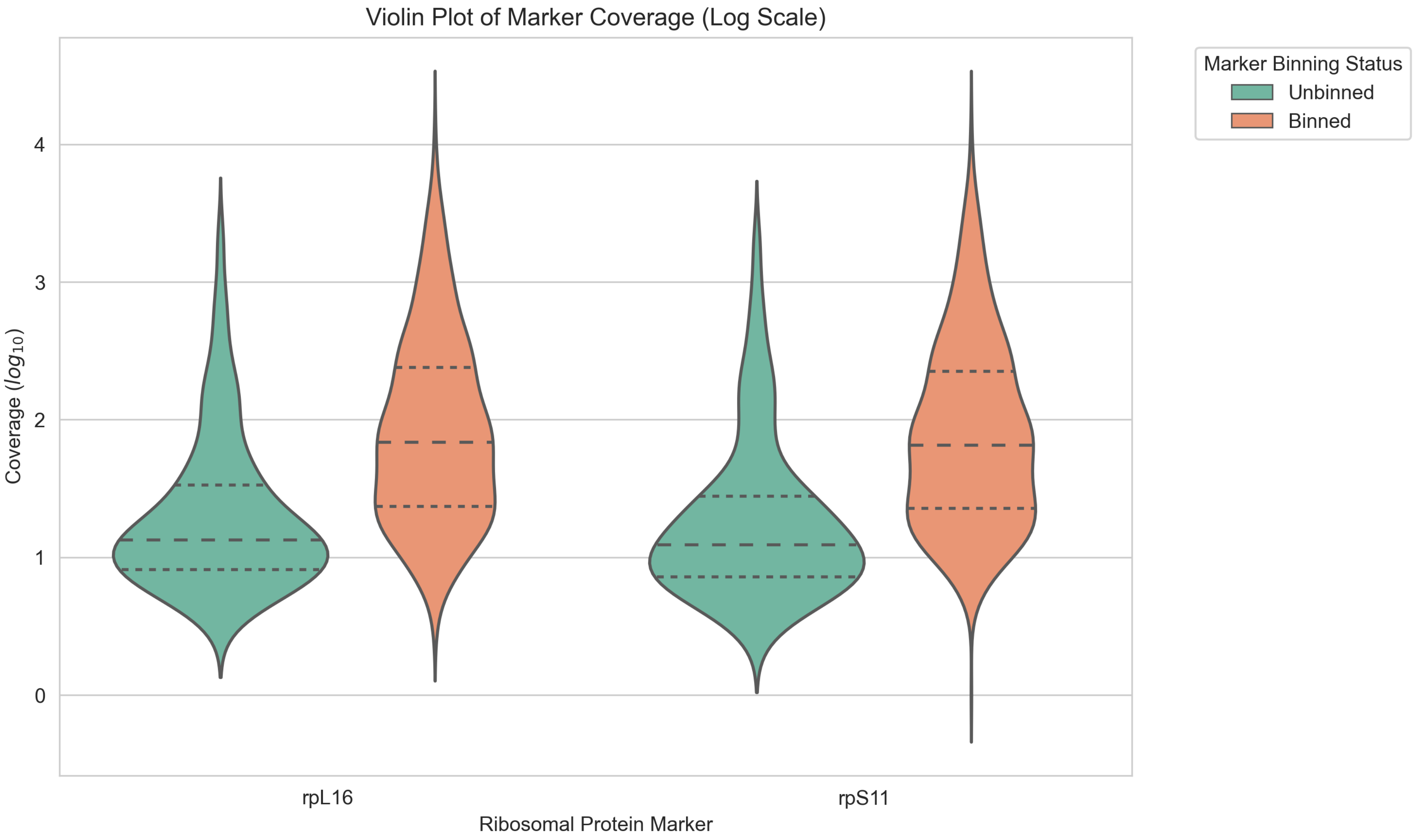

### Supplementary Figure 3

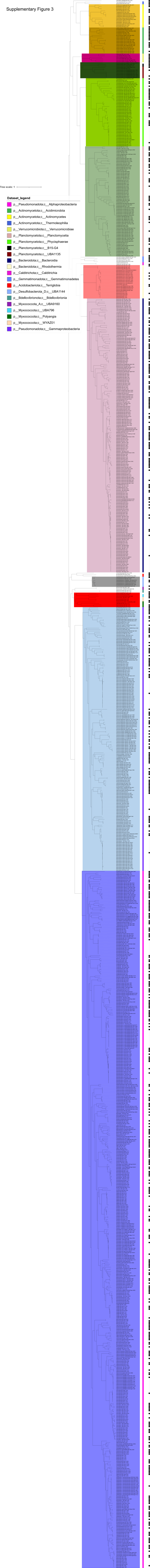

### Supplementary Figure 4

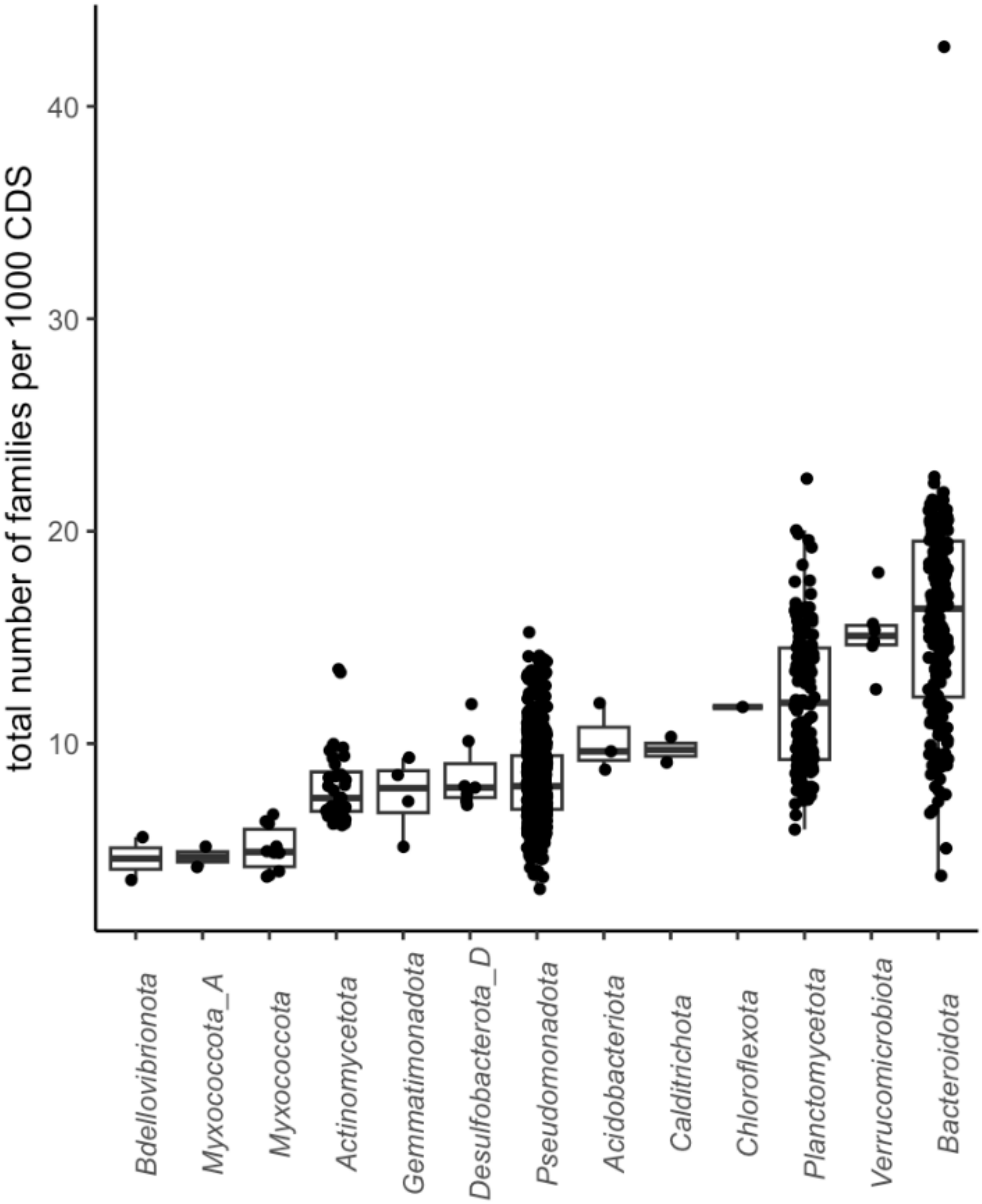

### Supplementary Figure 5

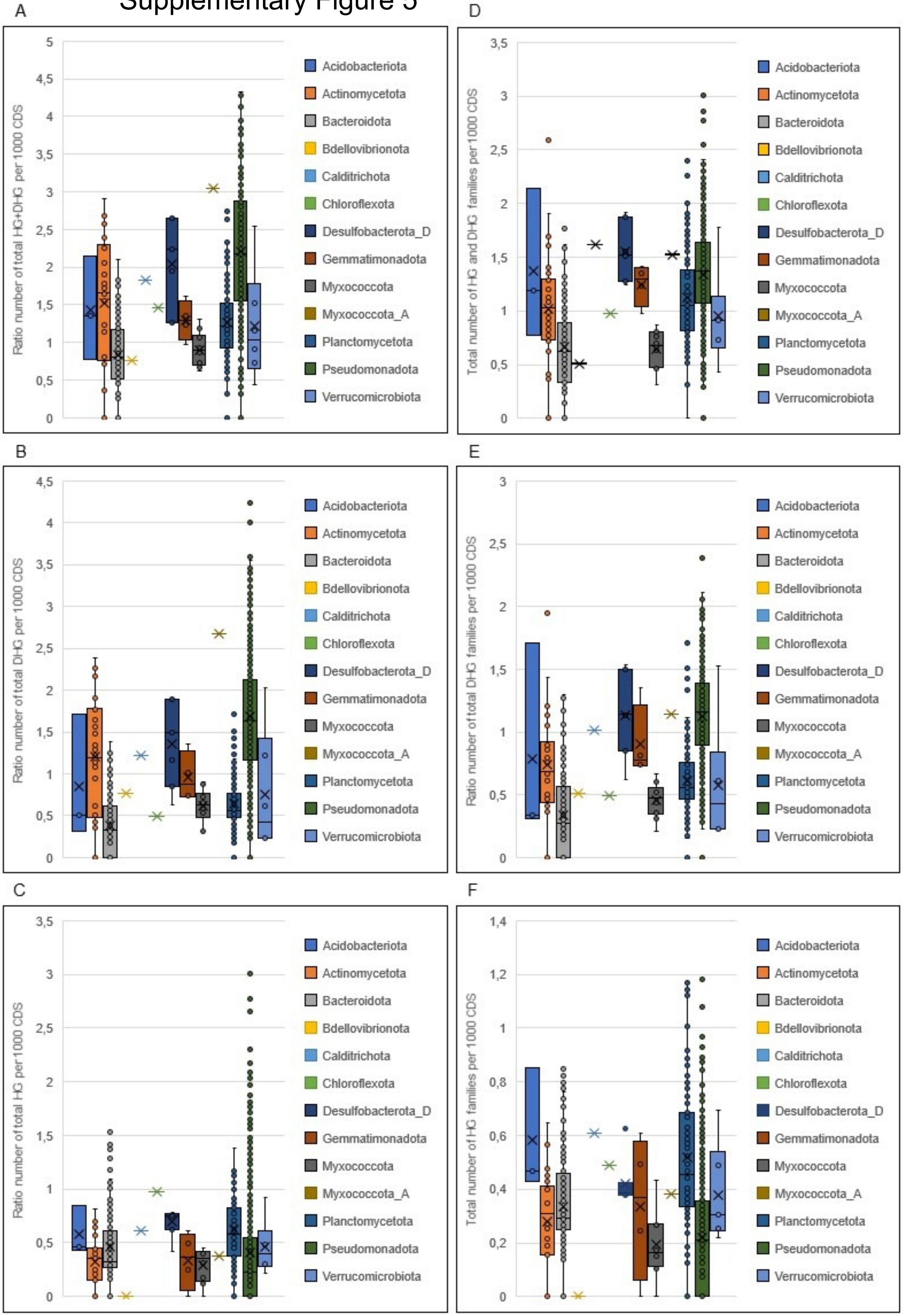

### Supplementary Figure 6

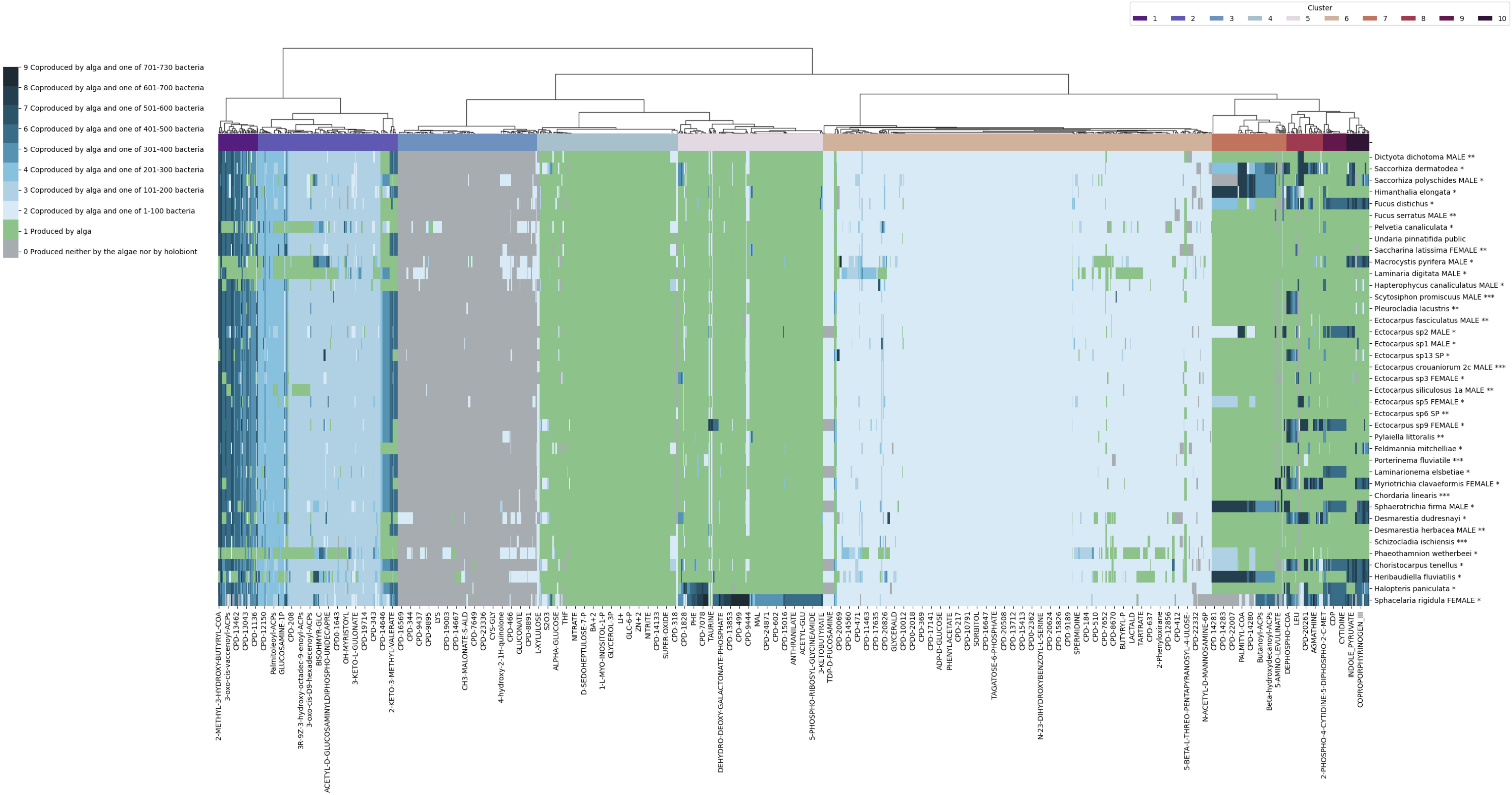

### Supplementary Figure 7

#### Significant p-values

| IDs | binomial test<br>P-value |
| --- | --- |
| Monounsaturated-acyl-ACPs | 1.4454533974993659e-11 |
| ACYL-ACP | 8.706176285241872e-11 |
| All-ACPs | 1.2785105109623096e-10 |
| Modified-Proteins | 5.553444304075462e-10 |
| Proteins | 2.1802092249598557e-9 |
| Polypeptides | 2.1802092249598557e-9 |
| Macromolecules | 4.171709629909181e-9 |
| Compounds-And-Elements | 4.171709629909212e-9 |
| Compounds | 4.171709629909212e-9 |
| Carotenes | 0.00001139984142764923[illegible] |

#### Ontosunburst of clusters 1 & 2 from the algae heatmap versus 1512 cpds: Classes enrichment

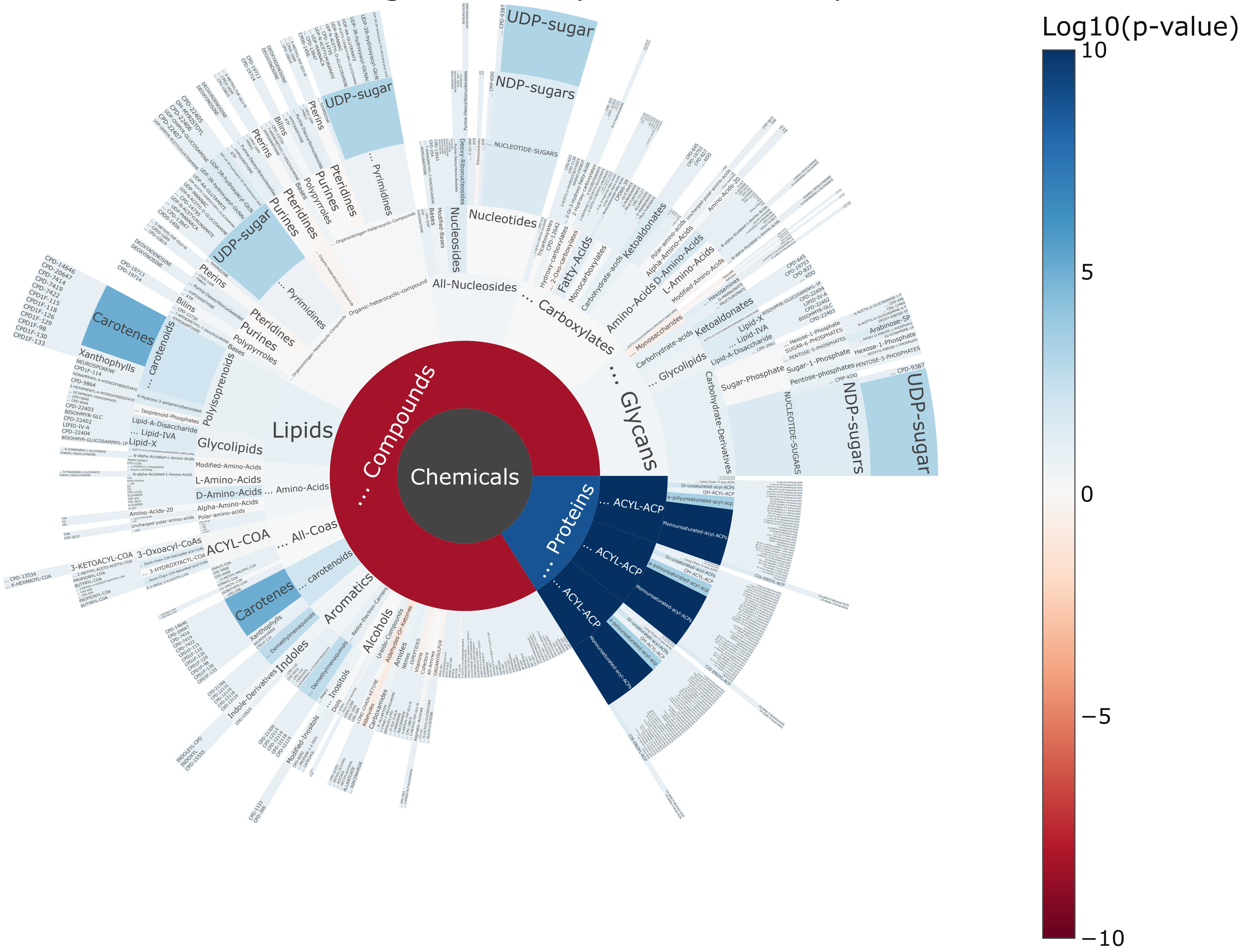

### Supplementary Figure 8

#### Significant p-values

| IDs | binomial test<br>P-value |
| --- | --- |
| Macromolecules | 1.2301316328157607e-11 |
| Compounds-And-Elements | 1.2301316328157704e-11 |
| Compounds | 1.2301316328157704e-11 |
| Proteins | 2.833434004426786e-11 |
| Polypeptides | 2.833434004426786e-11 |
| Modified-Proteins | 8.645263008831942e-11 |
| ACYL-ACP | 4.10696544527016e-10 |
| All-ACPs | 4.4371674230375803e-10 |

#### Ontosunburst of cluster 6 from the heatmap algae versus 1512 compounds: Classes enrichment

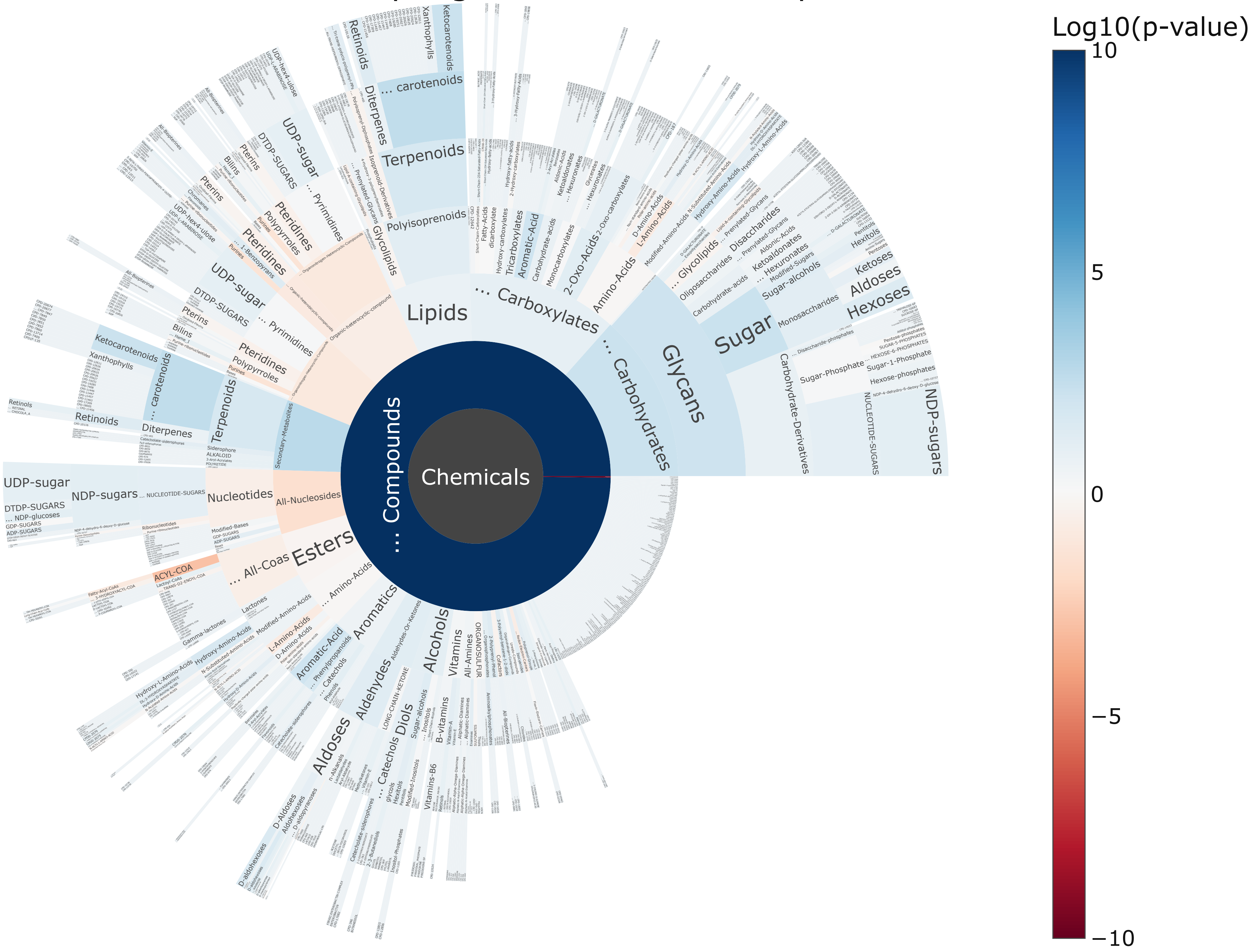

### Supplementary Figure 9

#### Significant p-values

| IDs | binomial test<br>P-value |
| --- | --- |
| Monounsaturated-acyl-ACPs | 9.463370851264448e-14 |
| ACYL-ACP | 4.160937321031401e-13 |
| All-ACPs | 6.065243651388644e-13 |
| Modified-Proteins | 2.576328167023161e-12 |
| Proteins | 9.998555677330837e-12 |
| Polypeptides | 9.998555677330837e-12 |
| Macromolecules | 1.9093166465907746e-11 |
| Compounds-And-Elements | 1.9093166465907953e-11 |
| Compounds | 1.9093166465907953e-11 |
| Tetraterpenes | 2.2480178160836442e-7 |
| carotenoids | 2.2480178160836442e-7 |
| Carotenes | 3.9320222487582415e-7 |
| Terpenoids | 0.000024197625343713978 |

#### Ontosunburst of 162 versus 1512 compounds: Classes enrichment representation

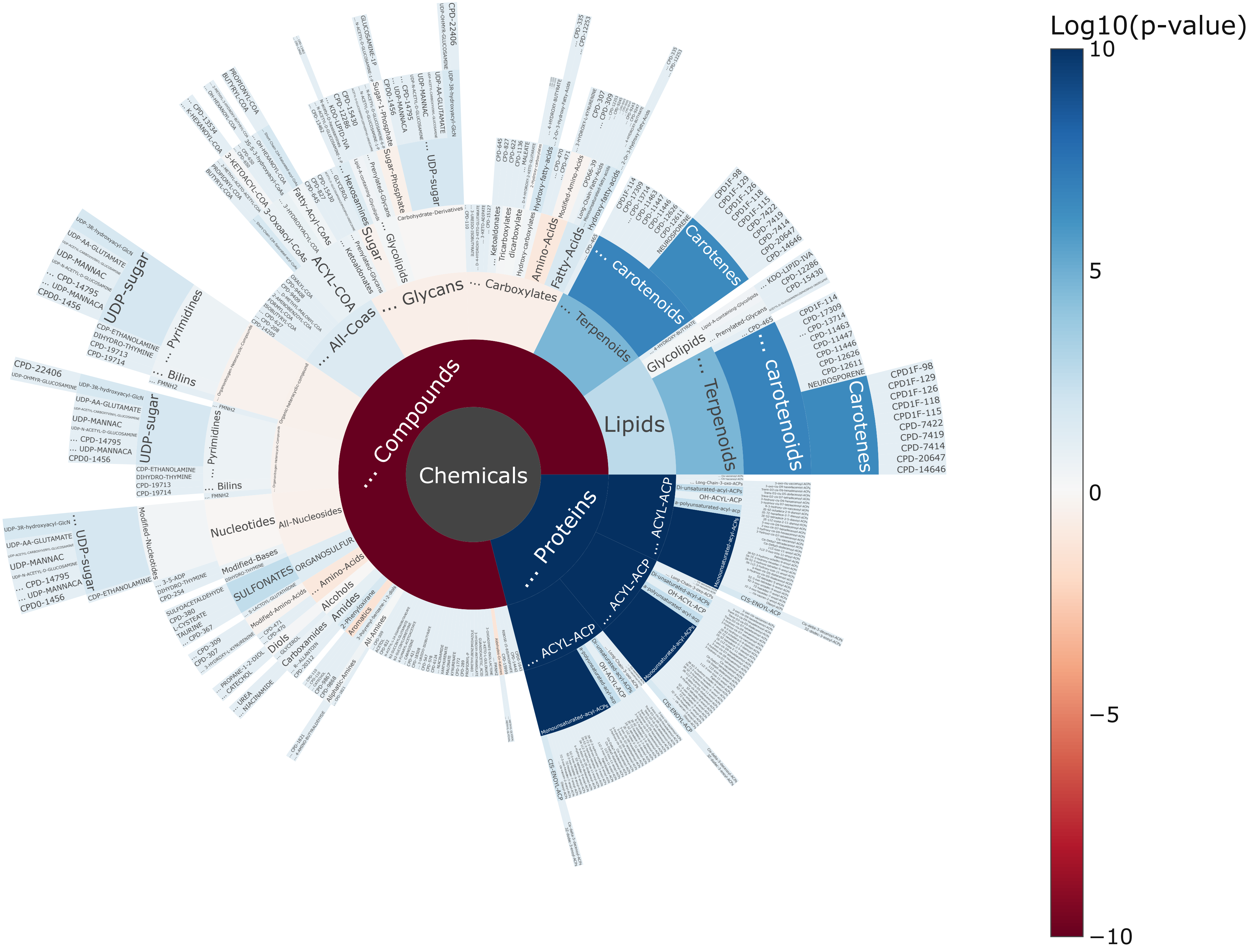

### Supplementary Figure 10

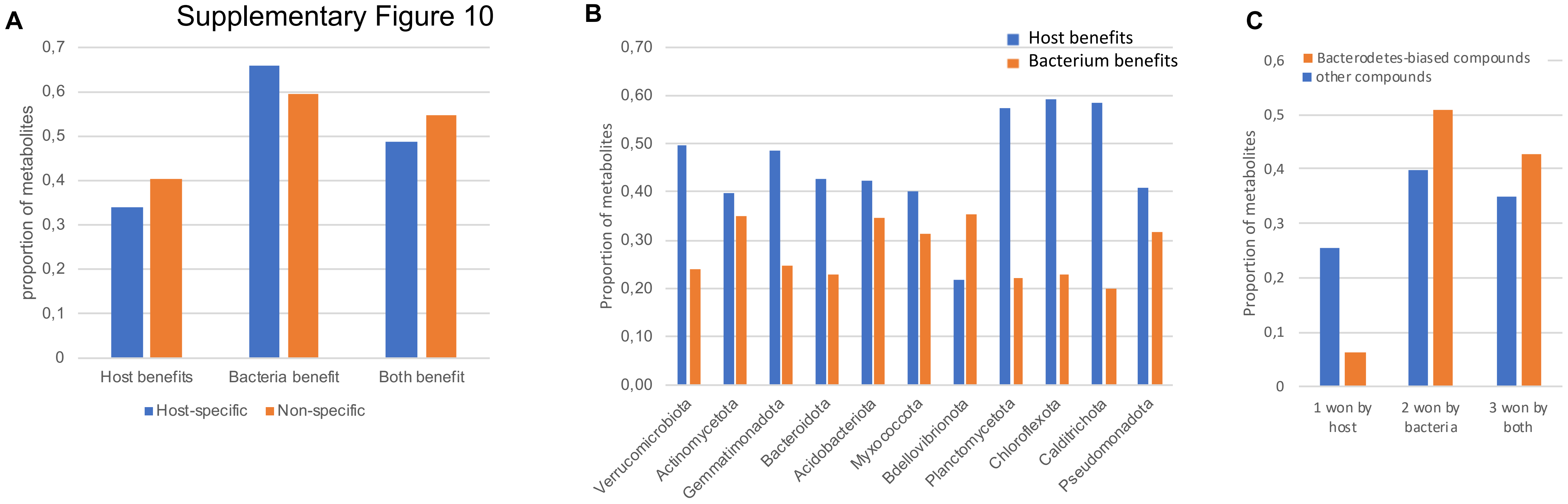
